# Modeling the substrate binding mode of the intramembrane protease RseP using AlphaFold 3 and molecular dynamics simulations

**DOI:** 10.64898/2026.12.04.771526

**Authors:** Masao Inoue, Remii Takahashi, Hiroaki Oheda, Toru Ekimoto, Tsutomu Yamane, Yohei Hizukuri, Terukazu Nogi, Yoshinori Akiyama, Mitsunori Ikeguchi

**Affiliations:** Graduate School of Medical Life Science, Yokohama City University, Yokohama, Kanagawa 230-0045, Japan; Graduate School of Drug Discovery Sciences, Osaka Metropolitan University, Sakai, Osaka 599-8531, Japan; RIKEN Center for Computational Science, Yokohama, Kanagawa 230-0045, Japan; Institute for Life and Medical Sciences, Kyoto University, Kyoto 606-8507, Japan

**Keywords:** S2P family, zinc metalloprotease, PDZ domain, protein structure prediction, lipid bilayer

## Abstract

RseP is an intramembrane metalloprotease that cleaves substrate transmembrane segments with an N-in/C-out topology. A recent cryo-EM structure of RseP from *Aquifex aeolicus* revealed a substrate-like polypeptide in the transmembrane cavity, but the model lacks assigned side chains and the substrate C-terminal segment. We used AlphaFold 3 and molecular dynamics simulations in a lipid bilayer to model two complexes: *Aa*RseP with a CyoE fragment and *Escherichia coli* RseP with RseA. The predicted *Aa*RseP–CyoE complex reproduced the substrate backbone arrangement in the cryo-EM structure, which postdates the AlphaFold 3 training cutoff, and provided the substrate side chains absent from the cryo-EM model. In three simulations of each complex, the substrate formed backbone hydrogen bonds with the membrane-reentrant β sheet, the conserved asparagine on TM3, and the PCT loop at corresponding positions in both systems, consistent with previous studies. The models also placed the substrate C terminus in the PDZ-C groove, a region not included in the cryo-EM model. Although this interaction has been reported not to contribute to substrate selection by RseP, the principal C-terminal hydrogen bonds observed in an isolated PDZ-C–peptide structure persisted in the simulations, with the scissile bond restrained near the catalytic zinc, suggesting that RseP PDZ-C, like canonical PDZ domains, stably binds a peptide C terminus. Contacts in the segment connecting the PCT region and PDZ-C varied among runs. These models suggest that RseP accommodates its substrate through spatially separated contacts, although the contribution of C-terminal binding to cleavage remains to be established.

## Introduction

Intramembrane proteases (IMPs) hydrolyze peptide bonds within lipid bilayers and occur in all three domains of life. IMPs that cleave substrate transmembrane (TM) segments comprise three families: site-2 protease (S2P), presenilin/signal peptide peptidase, and rhomboid [1,2]. S2P family members are metalloproteases involved in signal transduction and membrane protein quality control [3–5]. Many participate in regulated intramembrane proteolysis (RIP), in which a site-1 protease (S1P) removes the extracytoplasmic region of a membrane-anchored substrate before an S2P family member cleaves the remaining membrane-embedded segment [3,6,7]; others cleave substrates that have not undergone site-1 cleavage [5,9]. *Escherichia coli* RseP (*Ec*RseP) is a well-characterized member of this family. Following removal of the periplasmic domain of the anti-sigma factor RseA (216 residues) by DegS, *Ec*RseP cleaves the TM segment of the resulting degradation intermediate (residues 1–148, hereafter referred to as RseA; full-length RseA is not a substrate), leading to σ^E^ release and activation of the extracytoplasmic stress response (Fig. 1A) [6–8]. The released σ^E^ is an alternative sigma factor that directs transcription of genes for cell envelope biogenesis and quality control [8]. *Ec*RseP also cleaves FecR, remnant signal peptides, and several small membrane proteins including the toxin HokB; systematic analysis has identified additional candidate substrates [4,9,10]. Known substrates are single-pass TM proteins with an N-in/C-out topology but no obvious sequence homology. *Ec*RseP nevertheless discriminates among proteins with this topology, suggesting that recognition depends on features beyond a shared linear sequence.

**Figure 1.**
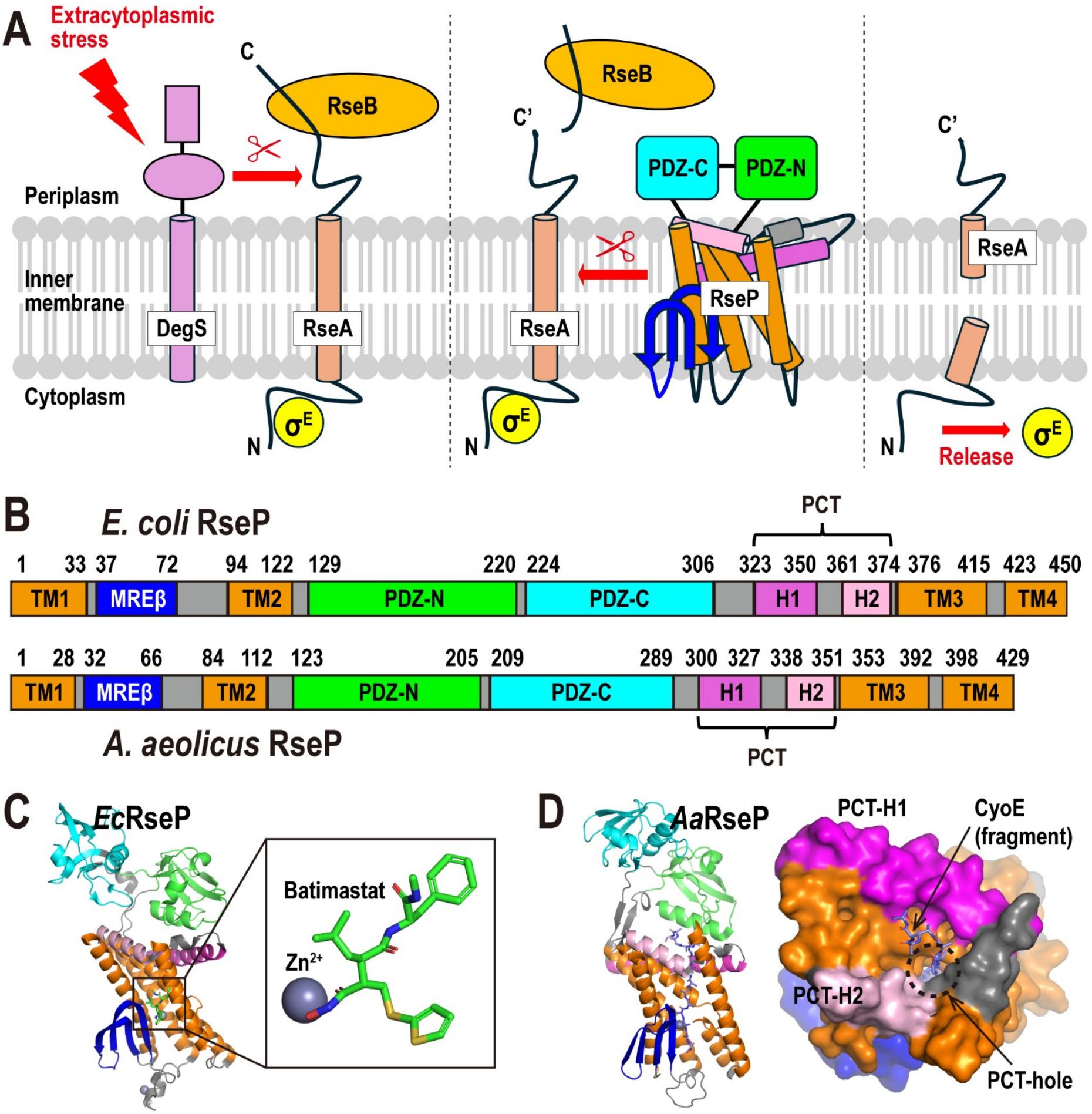
RseP architecture and substrate recognition. (A) Regulated intramembrane proteolysis of RseA. Extracytoplasmic stress induces RseB dissociation and DegS cleavage of the RseA periplasmic domain (site-1 cleavage). RseP subsequently cleaves the remaining TM segment (site-2 cleavage), leading to σ^E^ release into the cytoplasm. (B) Domain organization of *Ec*RseP and *Aa*RseP. Colors used throughout are orange, TM helices; blue, MREβ sheet; green, PDZ-N; cyan, PDZ-C; magenta, PCT-H1; pink, PCT-H2; and gray, connecting regions. (C) Crystal structure of batimastat-bound *Ec*RseP (PDB ID: 7W6X), with an enlarged view of the active site. (D) Cryo-EM structure of *Aa*RseP bound to the CyoE fragment (PDB ID: 9J83), shown in cartoon representation and as a surface viewed from the periplasm. The TM cavity and PCT-hole accommodate the bound substrate.

The crystal structure of full-length *Ec*RseP bound to the competitive inhibitor batimastat (PDB ID: 7W6X) defined the enzyme architecture (Fig. 1B, C) [11]. Four TM helices surround a hydrophilic TM cavity containing the catalytic zinc ion, which is coordinated by His22 and His26 on TM1 and Asp402 on TM3. As in other zinc metalloproteases, a water molecule between the metal and a catalytic glutamate (Glu23 in *Ec*RseP and Glu18 in *Aa*RseP) is expected to act as the nucleophile (Fig. S1). A four-stranded membrane-reentrant β sheet (MREβ sheet) lies near the active site. Batimastat adopts an extended conformation along its edge strand and forms hydrogen bonds with the backbone of Leu66 and the side chain of Asn394 on TM3. Asn394 is conserved in the S2P family, and substitutions at this position reduce proteolytic activity. These observations led to a model in which the MREβ sheet promotes local substrate unwinding through strand addition, a mechanism shared with many soluble metalloproteases [11,12]. In contrast, stabilization of the extended backbone by the conserved asparagine appears to be specific to the S2P family. On the periplasmic side, bacterial group I S2P family members contain a variable number of PDZ domains, and RseP contains tandem PDZ domains (PDZ-N and PDZ-C) followed by a PDZ C-terminal (PCT) region. Two helices, PCT-H1 and PCT-H2, and the intervening PCT loop form an opening (PCT-hole) above the periplasmic end of the TM cavity (Fig. 1D) [11,13,14].

A recent cryo-EM structure of RseP from the hyperthermophile *Aquifex aeolicus* (*Aa*RseP; PDB ID: 9J83) provided a view of substrate accommodation in the TM cavity (Fig. 1D) [14]. In the active-site mutant *Aa*RseP(E18Q), a polypeptide derived from the expression host occupied the cavity. Mass spectrometry identified a 28-residue fragment of *E. coli* heme o synthase (CyoE) encompassing TM9 and the C-terminal periplasmic tail, and an *in vivo* assay confirmed cleavage of a model substrate including the TM9 and C-terminal tail region of CyoE (HA-MBP-CyoE residues 257–296) by *Aa*RseP. The bound polypeptide passes through the TM cavity, with its C-terminal tail extending through the PCT-hole. This geometry is incompatible with direct lateral entry from the membrane and was proposed to stabilize the enzyme–substrate complex and contribute to substrate discrimination. Fifteen substrate residues were modeled, but their sequence could not be assigned because the side-chain densities were insufficient. The backbone carbonyl of the third residue appeared to coordinate the zinc ion, so this residue was designated P1, and the modeled residues were labeled P3–P1 and P1′–P12′ according to their positions relative to the zinc ion. The P3–P1 and P1′–P3′ segments adopt extended conformations alongside the MREβ edge strand, whereas P4′–P7′ contact Thr334–Gly336 of the PCT loop.

The available structures leave two aspects of substrate binding unresolved. The lack of assigned substrate side chains limits the identification of residue-specific contacts, and static structures do not establish which contacts persist in a membrane environment. The conformational variability of the bound substrate and its positioning relative to the catalytic zinc also remain unclear. These questions are relevant to inhibitor development. S2P homologs contribute to virulence and persistence in several bacterial pathogens, making them potential targets for antimicrobial agents [14,15]. However, inhibitors targeting the active site may also inhibit human S2P and other metalloproteases [14]. Substrate binding modes specific to individual bacterial homologs are therefore of interest.

We used AlphaFold 3 (AF3) [16] to model RseP–substrate complexes with explicit side chains and MD simulations to examine their interactions in a lipid bilayer. Two systems were studied using the same protocol: *Aa*RseP–CyoE, for which the cryo-EM structure permits direct comparison, and *Ec*RseP–RseA, for which the cleavage site is known biochemically but no complex structure is available. We analyzed residue contacts, hydrogen-bond occupancies, and residue fluctuations to identify shared and system-specific features of substrate accommodation.

## Materials and methods

### Structure prediction

Complex structures were predicted using AlphaFold 3 version 3.0.1 [16]. *Ec*RseP and *Aa*RseP sequences were obtained from PDB entries 7W6X [11] and 9J83 [14], respectively, and retained the C-terminal construct-derived residues: the eight-residue TEV-cleavage remnant GTENLYFQ in *Ec*RseP and an uncleaved His8 tag in *Aa*RseP. These residues are unresolved in both experimental structures. In the predicted models, they extended the TM4 C-terminal helix without contacting the substrate; the TM helices, including TM4, aligned closely with the experimental structures (Fig. S2). The initial *Ec*RseP–RseA prediction without σ^E^ used an *Ec*RseP sequence lacking these residues. RseA (UniProt ID: P0AFX7), σ^E^ (UniProt ID: P0AGB6), and CyoE (UniProt ID: P0AEA5) sequences were obtained from UniProt. For RseA, residues 1–148, corresponding to the DegS cleavage intermediate recognized by *Ec*RseP, were used instead of the full-length protein (216 residues); this segment is referred to as RseA throughout. The *Aa*RseP substrate comprised the 28-residue CyoE fragment identified by mass spectrometry in the cryo-EM study (Gly266–Ala293 of full-length CyoE) [14]. This fragment is numbered 1–28 throughout, with Gly1 and Ala28 corresponding to Gly266 and Ala293, respectively. Both *Aa*RseP(E18Q), matching the experimental construct, and wild-type *Aa*RseP were modeled. *Ec*RseP–RseA predictions were performed with and without σ^E^. The zinc ion was specified by its CCD code. Predictions were also performed with and without an explicit water molecule, specified as a SMILES string. No positional restraints were applied to the zinc ion or water. The initial *Ec*RseP–RseA prediction without σ^E^ used 5 fixed random seeds (25 structures). All other conditions were predicted with 100 seeds (500 structures) to sample a larger set of models. The highest-ranked model was selected for each condition.

Wild-type models predicted with an explicit water molecule were used for MD simulations. Models were inspected using PyMOL version 2.5.5, and per-residue pLDDT values were obtained from the AF3 output. Predicted models were compared with the experimental structures after alignment of the Cα atoms of the TM region (*Aa*RseP residues 1–28, 84–112, and 353–429; *Ec*RseP residues 1–33, 94–122, and 376–447), and Cα RMSDs were calculated using the RMSD Tool in VMD [17].

### Preparation of the membrane-embedded systems

Hydrogen atoms were added to each selected AF3 model using the Protein Preparation Wizard in Maestro (Schrödinger Release 2023-1) [18]. Each model was then positioned in the membrane by superposition on the corresponding entry in the PDBTM database [19], which assigns membrane boundaries to transmembrane protein structures: the entry for wild-type *Aa*RseP (PDB ID: 9J82), from the same cryo-EM study [14], for the *Aa*RseP–CyoE system, and the entry for *Ec*RseP (PDB ID: 7W6X) [11] for the *Ec*RseP–RseA system.

Membrane systems were constructed using CHARMM-GUI Membrane Builder [20–26] (Fig. S3). The predefined orientation was retained by selecting “Use PDB Orientation.” The protein, substrate, zinc ion, and predicted catalytic water were included. The system pH was set to 7.0, and the zinc-coordinating histidines (*Aa*RseP His17 and His21; *Ec*RseP His22 and His26) were assigned the HSD tautomer. Both membrane leaflets consisted of 1-palmitoyl-2-oleoyl-phosphatidylethanolamine (POPE), as phosphatidylethanolamine constitutes approximately 75% of *E. coli* inner-membrane phospholipids [27]. A rectangular simulation box was used with 22.5 Å water layers on both sides of the membrane. NaCl was added at 0.15 M, and the systems were neutralized. GROMACS-format inputs were generated using the CHARMM36m force field [28–30] for simulations in the NPT ensemble at 300 K. The *Aa*RseP–CyoE system contained 225 POPE molecules, 21,150 water molecules, 56 Na⁺ ions, and 71 Cl⁻ ions, totaling 99,297 atoms in an 89 × 89 × 132 Å box. The *Ec*RseP–RseA–σ^E^ system contained 223 POPE molecules, 26,887 water molecules, 80 Na⁺ ions, and 71 Cl⁻ ions, totaling 121,231 atoms in a 90 × 90 × 157 Å box (Table S1).

### Energy minimization and equilibration

All simulations were performed using GROMACS 2022.5 [31]. Energy minimization used the steepest descent algorithm for up to 5000 steps, with a maximum-force convergence threshold of 1000 kJ mol⁻¹ nm⁻¹. Van der Waals interactions were force-switched between 10 and 12 Å. Long-range electrostatics were calculated using particle mesh Ewald (PME) with a 12 Å real-space cutoff. Bonds involving hydrogen atoms were constrained using LINCS. During minimization, harmonic positional restraints were applied to the RseP backbone (4000 kJ mol⁻¹ nm⁻²), RseP side chains (2000 kJ mol⁻¹ nm⁻²), and lipids (1000 kJ mol⁻¹ nm⁻²), together with lipid dihedral restraints (1000 kJ mol⁻¹ rad⁻²). The substrate, zinc ion, catalytic water, and neutralizing ions were unrestrained.

Equilibration followed the standard six-stage CHARMM-GUI Membrane Builder protocol. The first three stages each lasted 125 ps with a 1 fs time step. The first stage used the NVT ensemble. Protein, membrane, and solvent were coupled separately to a 300 K bath using the velocity-rescaling thermostat, with initial velocities drawn from a Maxwell–Boltzmann distribution at 300 K. The final three stages each lasted 500 ps with a 2 fs time step in the NPT ensemble. Semi-isotropic pressure coupling used the C-rescale barostat at 1 bar, with a compressibility of 4.5 × 10⁻⁵ bar⁻¹ and a coupling time of 5.0 ps. Positional and dihedral restraints were progressively reduced; only a weak protein-backbone restraint remained in the final stage. The total equilibration time was 1.875 ns.

### Production simulations

Eight distance restraints were applied during production to maintain catalytic zinc coordination (Table S3, Fig. S4). Flat-bottomed restraints connected the zinc ion to the NE2 atoms of the two coordinating histidines (reference distance, 2.2 Å), both coordinating aspartate carboxylate oxygens (2.1 Å), the catalytic water oxygen (2.1 Å), and the P1 carbonyl oxygen (2.1 Å; CyoE Ser3 or RseA Ala108). Flat-bottomed upper-wall restraints with a reference distance of 4.5 Å were applied to both catalytic glutamate carboxylate oxygens. The restraint scheme and reference distances were identical in both systems, with a force constant of 2000 kJ mol⁻¹ nm⁻². Reference distances were selected from the energy-minimized structure and three equilibrated structures of each system. Three independent 100 ns production runs were performed for each system using different initial velocities. Coordinates were saved every 100 ps, and the final 50 ns of each run was analyzed. Zinc coordination was maintained in all runs.

### Analysis

Analyses used 500 snapshots per run, totaling 1,500 snapshots per system. Two residues of RseP and the substrate were considered in contact when any pair of their heavy atoms was within 4.0 Å. Contact frequency was defined as the fraction of analyzed snapshots containing the contact.

Intermolecular hydrogen bonds were identified using the VMD Hydrogen Bonds plugin [17], with a donor–acceptor distance of ≤3.5 Å and a donor–hydrogen–acceptor angle within 30° of linearity. Only polar atoms (N, O, S, and F) were considered as donors or acceptors. Occupancy was calculated separately for each run as the percentage of analyzed snapshots containing the hydrogen bond. Values are reported as the mean ± standard error of the mean across three runs; individual-run values are provided in Table S2.

For root-mean-square fluctuations (RMSF), frames were aligned using the Cα atoms of the RseP TM region (*Aa*RseP residues 1–28, 84–112, and 353–429; *Ec*RseP residues 1–33, 94–122, and 376–450), and residue RMSF values were calculated from Cα displacements relative to their time-averaged positions. Calculations were performed for the combined trajectories (Fig. 8A, B) and each run separately (Fig. S9). To assess local motion of the substrate C terminus, RMSF was also calculated after alignment to PDZ-C Cα atoms (Fig. S10).

Substrate segments were classified according to their contacting RseP elements (Fig. 8C). Region 1 encompasses the cleavage site (CyoE Gly1–Ile7; RseA Gly105–Leu112; P3 or P4 through P4′). Region 2 contacts the PCT region (CyoE Thr8–Val12; RseA Ala113–Gly117; P5′–P9′). Region 3 comprises the five C-terminal residues (CyoE His24–Ala28; RseA Lys144–Val148). The intermediate region connects regions 2 and 3 (CyoE Met13–Ser23; RseA Val118–Gly143). The boundaries of regions 1 and 2 were placed at the same substrate positions relative to the cleavage site in both systems, whereas region 3 was defined as the five C-terminal residues of each substrate.

## Results

### The predicted *Aa*RseP–CyoE complex reproduces the cryo-EM structure

We first evaluated AF3 against the cryo-EM structure of the *Aa*RseP–CyoE complex. Predictions included *Aa*RseP(E18Q), the 28-residue CyoE fragment, and a zinc ion. Of the models generated with 100 seeds, the model with the highest ranking score was selected. The RseP portion of this model agreed closely with the cryo-EM structure (PDB ID: 9J83) [14] in the TM region, MREβ sheet, and PCT region, with Cα root-mean-square deviations (RMSDs) of 0.61, 0.99, and 0.93 Å, respectively, after alignment of the TM-region Cα atoms; the zinc ion was displaced by 0.9 Å (Table S4). In contrast, the PDZ tandem was positioned differently relative to the TM region (Cα RMSDs of 3.6 Å for PDZ-N and 11.5 Å for PDZ-C), although each domain agreed closely when aligned on itself (0.77 and 1.26 Å). The PDZ domains are also arranged differently in the two *Aa*RseP cryo-EM structures, 9J82 and 9J83 (Cα RMSDs of 10.0 Å for PDZ-N and 4.5 Å for PDZ-C after alignment on the TM region). After the same TM-region alignment to 9J83, the substrate Cα RMSD was 1.62 Å (Fig. 2A). Because the sequence of the bound polypeptide was not assigned in the cryo-EM structure, this comparison assumed that the N-terminal residue of the cryo-EM model (P3) corresponds to the N terminus of the CyoE fragment, so that CyoE residues 1–15 were compared with P3–P12′. For the wild-type model with water used for the simulations (Fig. 2B), the corresponding Cα RMSDs were 0.63 Å for the TM region and 1.06 Å for the substrate (Table S4).

**Figure 2.**
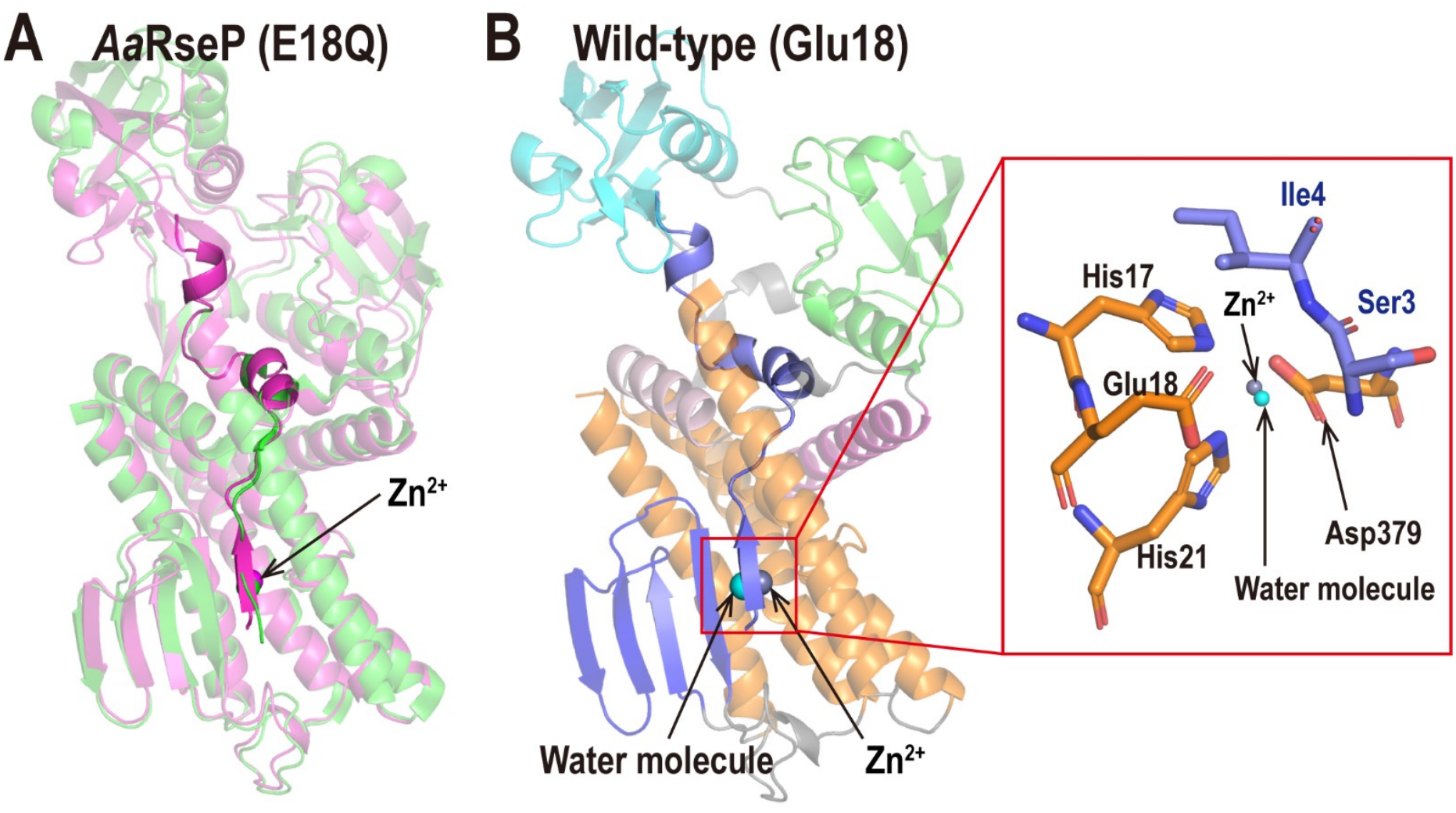
Comparison of the predicted *Aa*RseP–CyoE complex with the cryo-EM structure. (A) Predicted *Aa*RseP(E18Q)–CyoE structure (magenta) aligned to the cryo-EM structure (PDB ID: 9J83; green) using Cα atoms of the TM region (TM1, TM2, TM3, and TM4). The substrate Cα RMSD over CyoE residues 1–15 (P3– P12′), assuming that P3 corresponds to the CyoE N terminus, is 1.62 Å. (B) Predicted wild-type *Aa*RseP–CyoE complex with a zinc ion and an explicit water molecule, used for MD simulations. The enlarged active-site view shows the Ser3 (P1) carbonyl facing the zinc ion and Ile4 (P1′) adjacent to the MREβ edge strand. The input water was positioned between the zinc ion and Glu18 without positional restraints.

The predicted substrate segment flanking the cleavage site adopted an extended conformation antiparallel to the MREβ edge strand, as in the cryo-EM model. The Ser3 backbone carbonyl faced the zinc ion at the P1 position, and Ile4 and Ile5 occupied the P1′ and P2′ positions adjacent to Gly62 and Asn371, respectively. In the cryo-EM structure, the CyoE residue at each position could not be identified because the sequence was not assigned, and additional residues may precede the visible N-terminal end. If the N-terminal residue of the cryo-EM model (P3) corresponds to Gly1 of the CyoE fragment, the predicted residue positions agree with the cryo-EM model. The wild-type model predicted with an explicit water molecule retained this backbone arrangement and was selected for MD simulations. The water was positioned between the zinc ion and Glu18, 2.1 Å from the metal, without positional restraints (Fig. 2B). Thus, AF3 reproduced the substrate backbone arrangement of the cryo-EM model and placed CyoE Ser3 at P1, a residue assignment that the cryo-EM structure did not determine.

### Including σ^E^ improves the predicted *Ec*RseP–RseA binding geometry

Initial *Ec*RseP predictions included the enzyme, RseA (residues 1–148, the DegS cleavage intermediate), and a zinc ion (5 seeds). In the selected model, the segment flanking the RseA TM region extended across the cytoplasmic surface of *Ec*RseP and partially re-entered the membrane. The cleavage-site segment remained helical, and the scissile Ala108–Cys109 bond was 10.5 Å from the zinc ion (Fig. 3A), an arrangement incompatible with cleavage.

**Figure 3.**
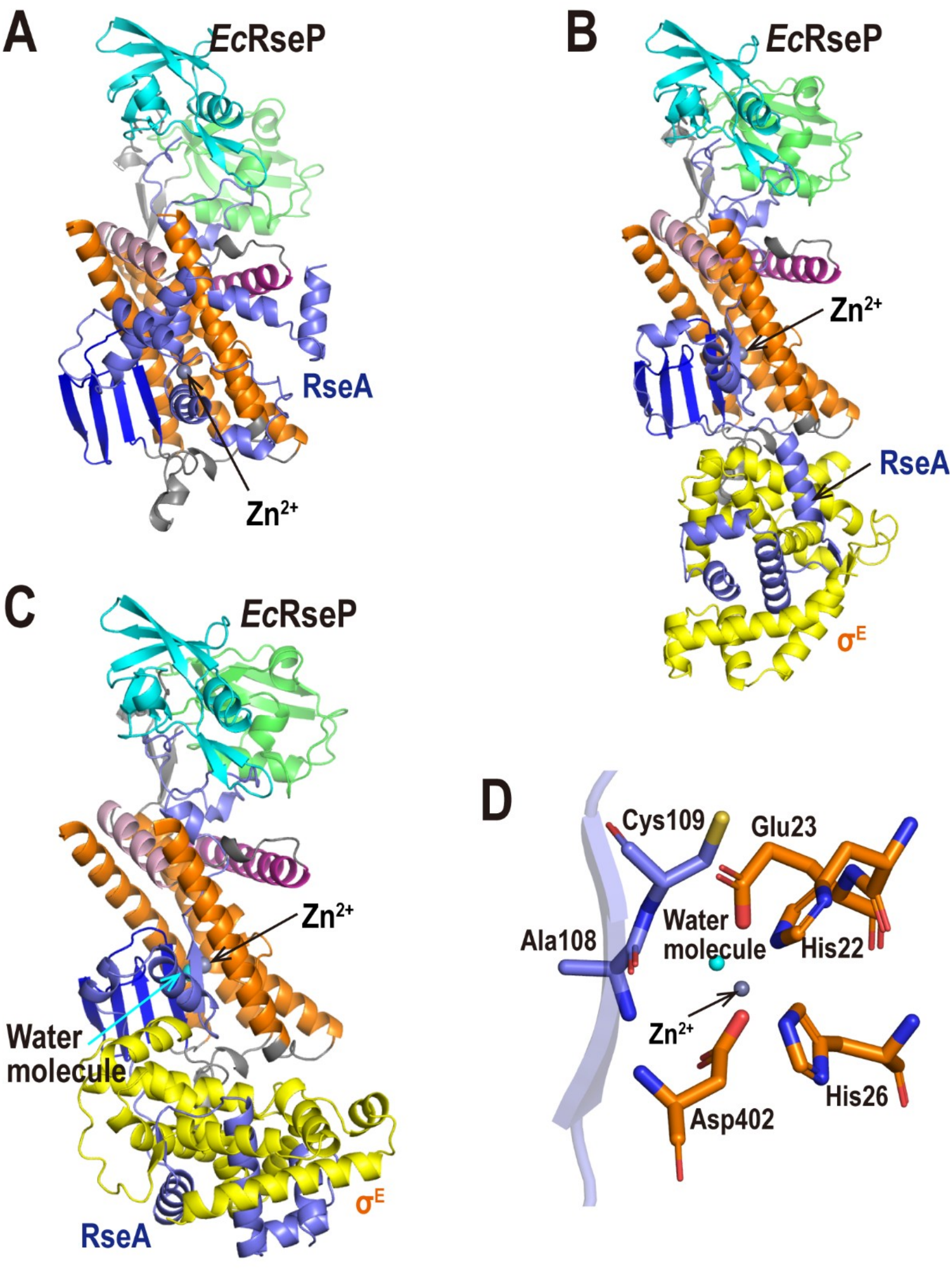
Effect of σ^E^ on prediction of the *Ec*RseP–RseA complex. *Ec*RseP is colored as in Fig. 1B, RseA in slate, and σ^E^ in yellow. (A) Model predicted from *Ec*RseP, RseA, and a zinc ion. The segment flanking the RseA TM region extends across the cytoplasmic surface, and the helical cleavage-site segment is 10.5 Å from the zinc ion. (B) Model predicted with σ^E^. The RseA cytoplasmic region binds σ^E^, and the cleavage-site segment adopts an extended conformation along the MREβ sheet. The Ala108 carbonyl oxygen is 2.9 Å from the zinc ion. (C) Model predicted with σ^E^ and an explicit water molecule, used for MD simulations. (D) Enlarged active-site view of (C), showing the water between the zinc ion and Glu23, the zinc ligands His22, His26, and Asp402, and the scissile Ala108–Cys109 bond.

Including σ^E^ positioned the RseA cytoplasmic region in complex with its physiological partner, whose crystal structure with the RseA cytoplasmic domain has been reported [32]. The cleavage-site segment adopted an extended β conformation along the MREβ sheet, and the Ala108 carbonyl oxygen was 2.9 Å from the zinc ion (Fig. 3B). Addition of an explicit water molecule produced the model selected for simulation. The water was positioned between the zinc ion and Glu23 without positional restraints, while the Ala108 carbonyl oxygen was 3.5 Å from the metal (Fig. 3C, D; Fig. S5C, D). Relative to the batimastat-bound crystal structure (PDB ID: 7W6X) [11], the *Ec*RseP portion of this model had Cα RMSDs of 0.80, 0.75, and 1.51 Å for the TM region, MREβ sheet, and PCT region, respectively, after alignment on the TM region, and the zinc ion was displaced by 0.87 Å. As in *Aa*RseP, the PDZ tandem was positioned differently (Cα RMSDs of 15.3 Å for PDZ-N and 21.1 Å for PDZ-C), whereas each domain agreed closely when aligned on itself (0.47 and 0.54 Å; Table S4).

*Ec*RseP cleaves RseA between Ala108 and Cys109. Among the input conditions examined, a conformation consistent with this cleavage site was obtained only when σ^E^ was included. Because σ^E^ binds the RseA cytoplasmic region away from the protease active site, its effect is likely indirect. Binding to σ^E^ may restrict conformations of the cytoplasmic segment that would otherwise interfere with substrate accommodation.

### Input conditions have limited structural effects, and prediction confidence varies by region

The predicted complexes were largely unchanged by restoration of wild-type *Aa*RseP or addition of the catalytic water (Fig. S5). The E18Q model was therefore used for comparison with the cryo-EM structure, and the wild-type model for MD simulations. At the active site, however, the distance between the P1 carbonyl oxygen and the zinc ion increased. In *Aa*RseP–CyoE, it was 3.1 Å in the E18Q model without water, 3.7 Å in the wild-type model without water, and 3.9 Å in the wild-type model with water. In *Ec*RseP–RseA, addition of water increased it from 2.9 to 3.5 Å (Fig. S5B, D; Table S5). In all predicted models, this distance exceeded that expected for direct metal coordination. The carbonyl oxygen approached the metal during subsequent energy minimization in the membrane.

Because the MD simulations started from these predicted complexes, we examined per-residue confidence to identify which parts of the starting models were reliable (Fig. S6). In both systems, the substrate segment around the cleavage site within the TM cavity had pLDDT values above 70, supporting the active-site geometry analyzed below. In contrast, pLDDT values were below 70, and locally below 50, in the periplasmic intermediate region and the C-terminal region bound to PDZ-C.

### Energy minimization brings the P1 carbonyl into the zinc coordination sphere

Each model was embedded in a POPE bilayer and energy-minimized. Positional restraints were applied to RseP and the lipids, but the substrate, zinc ion, and catalytic water were unrestrained.

Energy minimization brought the P1 carbonyl oxygen into the zinc coordination sphere without a distance restraint. The distance between this oxygen and the zinc ion decreased from 3.9 Å (CyoE Ser3) and 3.5 Å (RseA Ala108) in the AF3 models to 2.1 Å in both systems. For comparison, the zinc ion and the carbonyl oxygen at the corresponding position are 2.3 Å apart in the *Aa*RseP(E18Q)–CyoE cryo-EM structure, under the residue correspondence assumed above (Table S5). The zinc ion was then coordinated by the two histidines, the aspartate, the catalytic water, and the P1 carbonyl oxygen, and the catalytic glutamate formed a hydrogen bond with the water (Fig. 4B, C; Fig. S7 shows the individual distances). Reference distances for the restrained production simulations were selected from the minimized and subsequently equilibrated structures.

**Figure 4.**
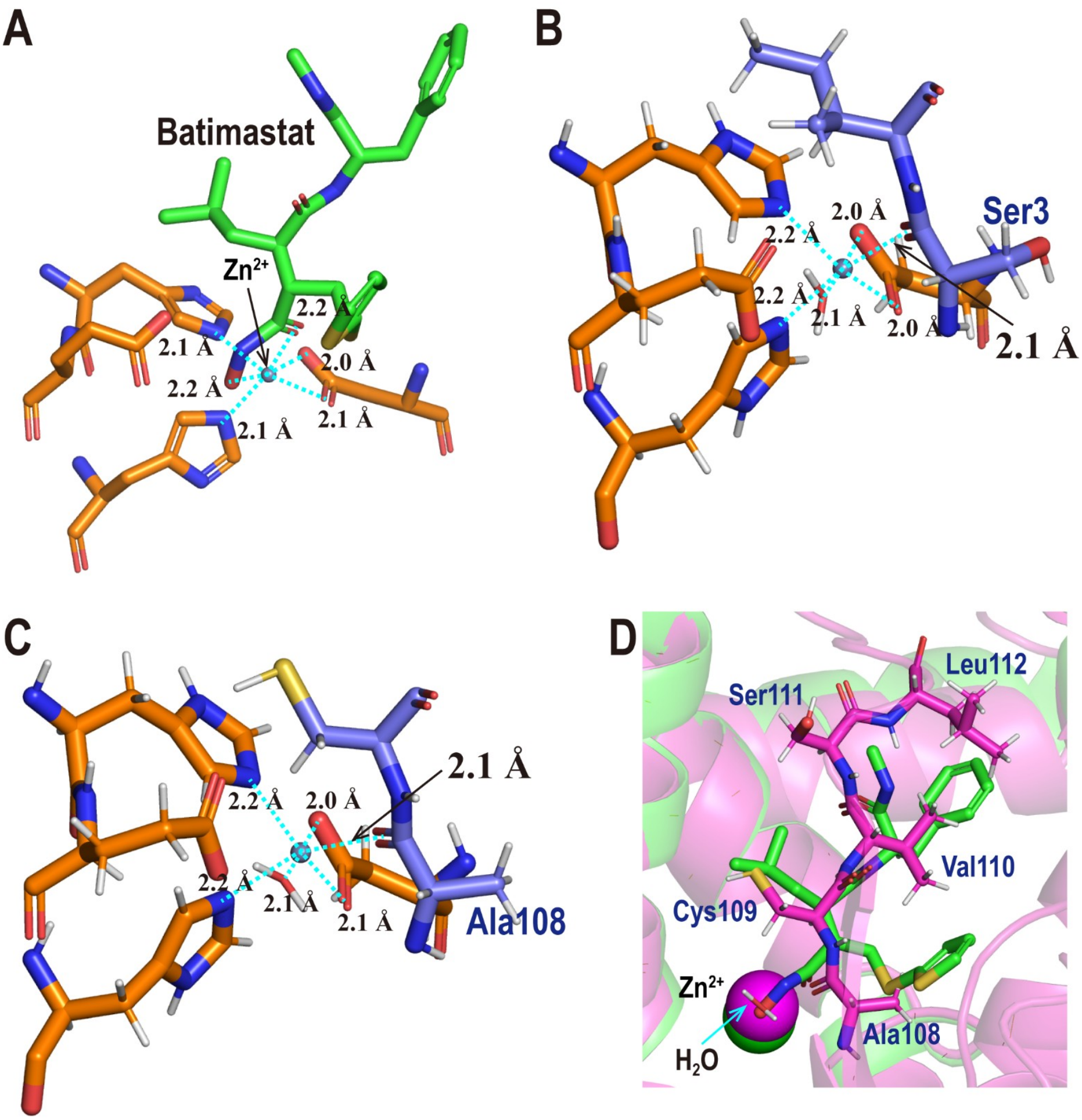
Active-site structures after energy minimization in a membrane. (A) Active site of the batimastat-bound *Ec*RseP crystal structure (PDB ID: 7W6X). (B, C) *Aa*RseP–CyoE and *Ec*RseP–RseA, respectively, after minimization in a POPE bilayer. Zinc coordination involves two histidines, the aspartate carboxylate, catalytic water, and P1 carbonyl oxygen. (D) Minimized *Ec*RseP–RseA model (RseA, magenta) aligned to PDB entry 7W6X (batimastat, green) using Cα atoms of the TM region. RseA P2–P4′ overlaps the cavity region occupied by the inhibitor.

This arrangement resembles the zinc coordination in the batimastat-bound *Ec*RseP crystal structure, in which two histidines and an aspartate coordinate the metal and the inhibitor contributes two hydroxamate oxygens, each at 2.2 Å (Fig. 4A) [11]. In the substrate models, the water and P1 carbonyl oxygen occupy the corresponding ligand coordination positions. In the AF3 model of *Ec*RseP–RseA aligned on the TM region, the water oxygen and the Ala108 carbonyl oxygen lay 1.0 and 1.5 Å, respectively, from the corresponding hydroxamate oxygens of the inhibitor (Table S5).

After alignment of the Cα atoms of the TM region, the P2–P4′ segment of RseA (Ala107–Leu112) overlapped the cavity region occupied by batimastat in PDB entry 7W6X (Fig. 4D). This overlap is consistent with competitive inhibition. It does not imply a direct correspondence between individual RseA residues and batimastat substituents.

### Contacts between RseP and the substrate are localized in three regions

Following equilibration, three independent 100 ns simulations were performed for each membrane-embedded complex with distance restraints on zinc coordination. The final 50 ns of each run was analyzed. A residue pair was considered in contact when any two heavy atoms were within 4.0 Å, and its contact frequency was calculated as the fraction of analyzed snapshots satisfying this criterion.

Substrate contacts were localized in three regions in both systems (Figs. 5 and 6). Region 1 surrounds the cleavage site and contacts TM1, the MREβ edge strand, and TM3. Region 2 contacts PCT-H1, the PCT loop, and TM3, whereas region 3 comprises the C-terminal segment bound to PDZ-C (Fig. 5B, D). RseP residues with contact frequencies of at least 90% were located in these structural elements (Fig. 5A, C). The residue-pair contact maps showed a similar distribution in the two systems, extending from the active-site region through the PCT region to PDZ-C (Fig. 6A, B).

**Figure 5.**
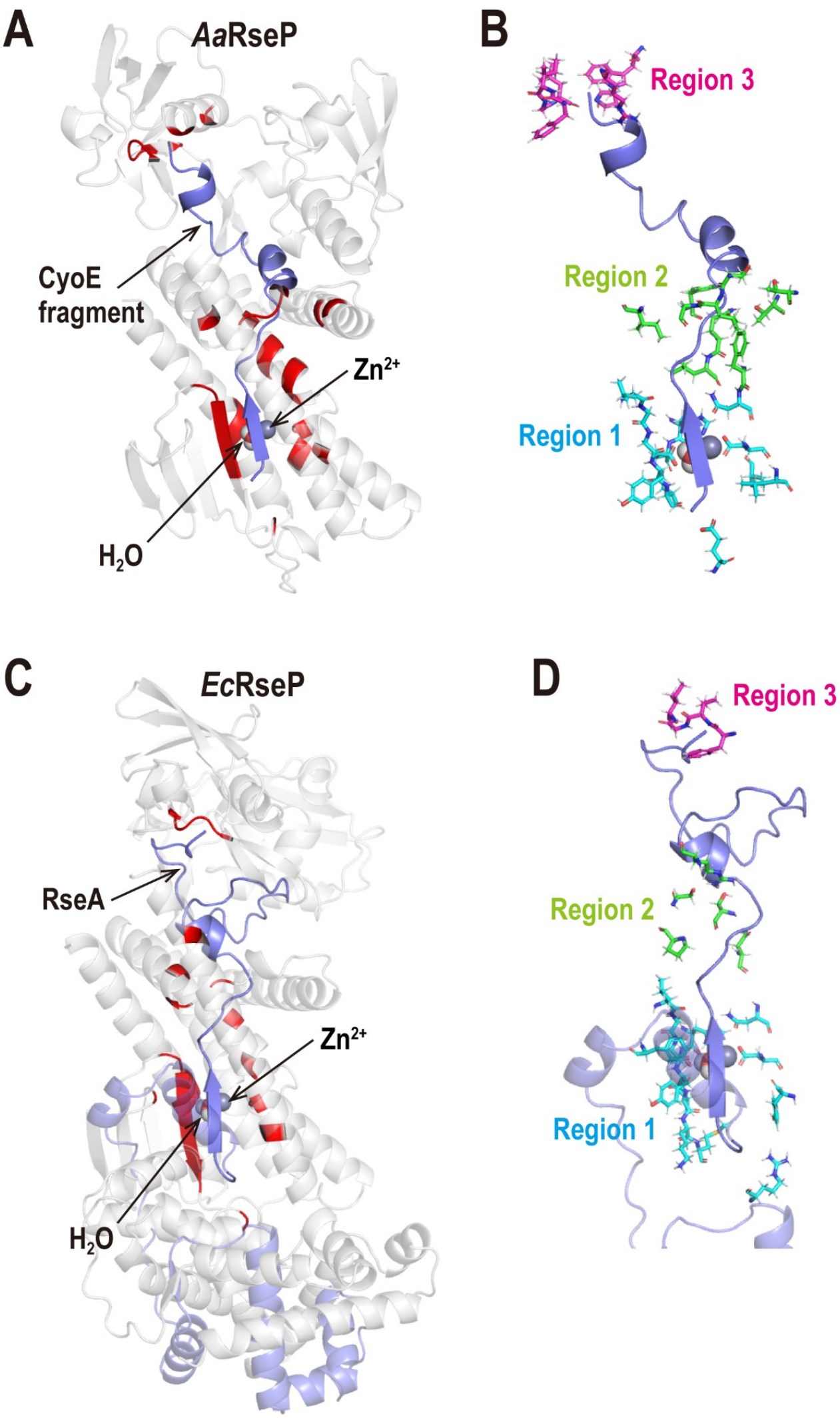
RseP residues contacting the substrate. (A, B) *Aa*RseP–CyoE. (C, D) *Ec*RseP–RseA. In (A) and (C), RseP is white, residues with substrate contact frequencies of at least 90% are red, and the substrate is slate. In (B) and (D), the substrate and contacting RseP residues are shown, with the latter in stick representation. Contact regions are colored cyan (region 1), green (region 2), and magenta (region 3).

**Figure 6.**
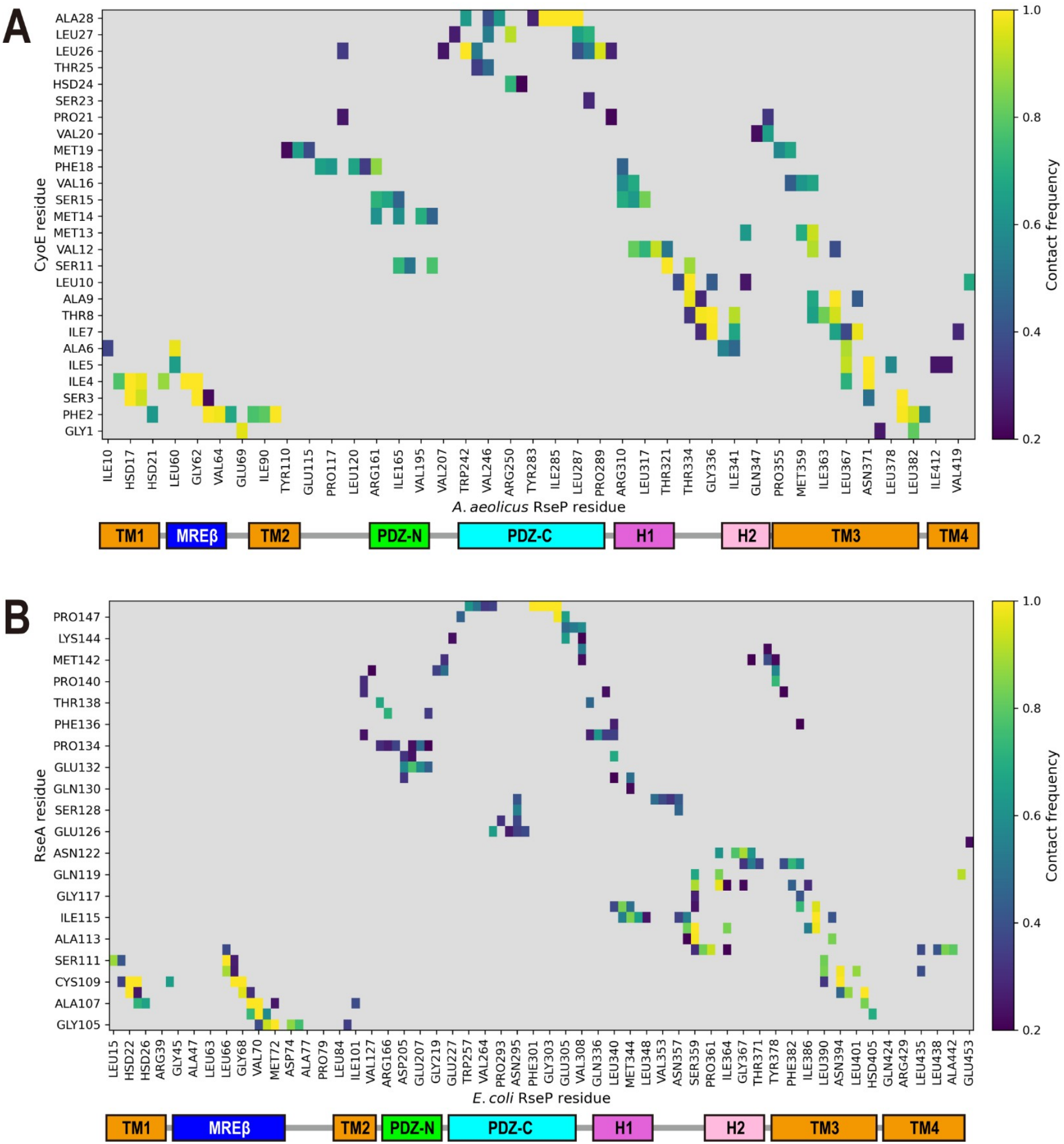
RseP–substrate residue-pair contact frequencies. (A) *Aa*RseP–CyoE. (B) *Ec*RseP–RseA. Frequencies were calculated from the combined trajectories. Residue pairs with contact frequencies below 0.2 are omitted. The bar below each panel indicates RseP domains, colored as in Fig. 1B.

The segment between regions 2 and 3 formed fewer contacts, with lower frequencies. CyoE Met13–Ser23 and RseA Val118–Gly143 contacted PDZ-N, PDZ-C, and PCT-H1, but the interacting residue pairs varied among runs (Fig. 6). By comparison, contact maps for regions 1–3 were similar across the three runs (Fig. S8).

### Substrate hydrogen bonds are consistent with structural and mutational data

Hydrogen bonds in the three contact regions were reproducible among runs, whereas those in the intermediate region were run-dependent. Of the intermolecular hydrogen bonds with mean occupancies of at least 50%, 15 of 17 in *Aa*RseP–CyoE and 12 of 14 in *Ec*RseP–RseA were located in regions 1–3 (Tables 1 and 2; Fig. 7A, B), and all of these formed in each of the three runs (Table S2). The remaining two in each system were in the intermediate region, which also had low prediction confidence (Fig. S6), and each was essentially absent (occupancy ≤3%) in one run (Table S2).

**Figure 7.**
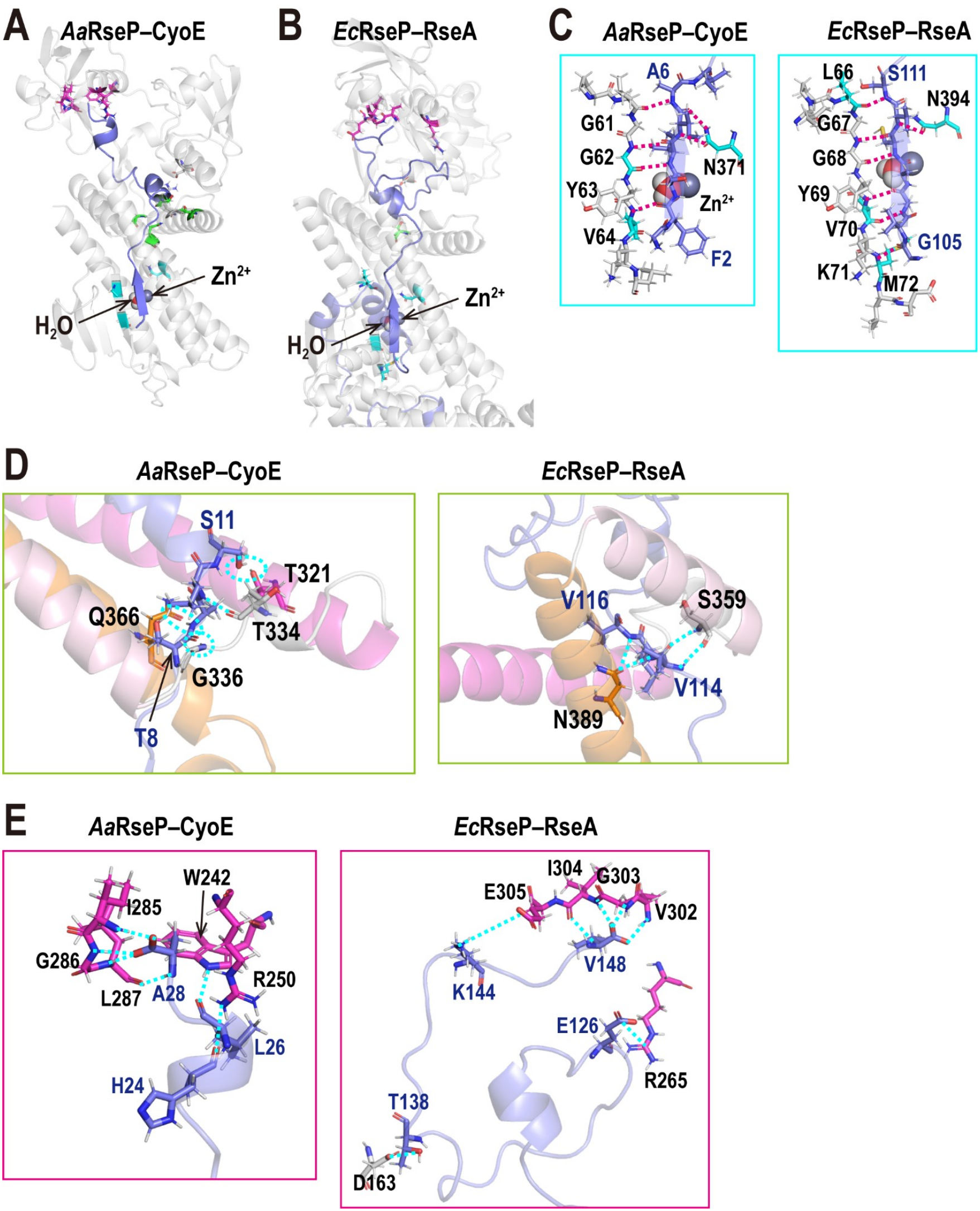
Hydrogen bonds between RseP and the substrate. (A, B) Residues participating in hydrogen bonds with mean occupancies of at least 50% in *Aa*RseP–CyoE and *Ec*RseP–RseA, respectively. Substrate regions are colored as in Fig. 5. (C) Backbone hydrogen bonds near the cleavage site involving the MREβ edge strand and conserved TM3 asparagine in *Aa*RseP–CyoE (left) and *Ec*RseP–RseA (right). (D) Region 2 hydrogen bonds involving the PCT loop and side chains from TM3 and PCT-H1. (E) Hydrogen bonds between the substrate C-terminal carboxylate and the PDZ-C groove.

**Table 1.** Hydrogen bonds between *Aa*RseP and CyoE with mean occupancies of 50% or more. Values are the mean ± standard error over the three runs.

| **Donor** | **Acceptor** | **Occupancy [%]** |
|---|---|---|
| *Aa*RseP-GLY336-Main | CyoE-THR8-Main | 85.5 ± 2.1 |
| *Aa*RseP-ILE285-Main | CyoE-ALA28-OT | 84.9 ± 1.5 |
| CyoE-LEU10-Main | *Aa*RseP-THR334-Main | 84.9 ± 3.2 |
| *Aa*RseP-ASN371-Side | CyoE-ILE5-Main | 77.3 ± 2.7 |
| CyoE-ALA28-Main | *Aa*RseP-LEU287-Main | 77.2 ± 1.7 |
| *Aa*RseP-LEU287-Main | CyoE-ALA28-OT | 69.4 ± 3.3 |
| CyoE-SER15-Side | *Aa*RseP-ASP162-Side | 64.9 ± 31.9 |
| CyoE-SER11-Side | *Aa*RseP-THR321-Side | 64.1 ± 1.1 |
| CyoE-THR8-Main | *Aa*RseP-GLY336-Main | 63.9 ± 5.0 |
| CyoE-ILE4-Main | *Aa*RseP-GLY62-Main | 63.6 ± 3.2 |
| CyoE-ILE5-Main | *Aa*RseP-ASN371-Side | 60.9 ± 6.6 |
| *Aa*RseP-GLY286-Main | CyoE-ALA28-OT | 60.5 ± 3.6 |
| CyoE-ALA9-Main | *Aa*RseP-GLN366-Side | 60.5 ± 10.6 |
| *Aa*RseP-TRP242-Side | CyoE-LEU26-Main | 55.7 ± 2.8 |
| *Aa*RseP-ARG250-Side | CyoE-HSD24-Main | 54.8 ± 11.4 |
| *Aa*RseP-ARG310-Side | CyoE-SER15-Main | 54.6 ± 27.7 |
| *Aa*RseP-VAL64-Main | CyoE-PHE2-Main | 51.5 ± 5.9 |

**Table 2.**
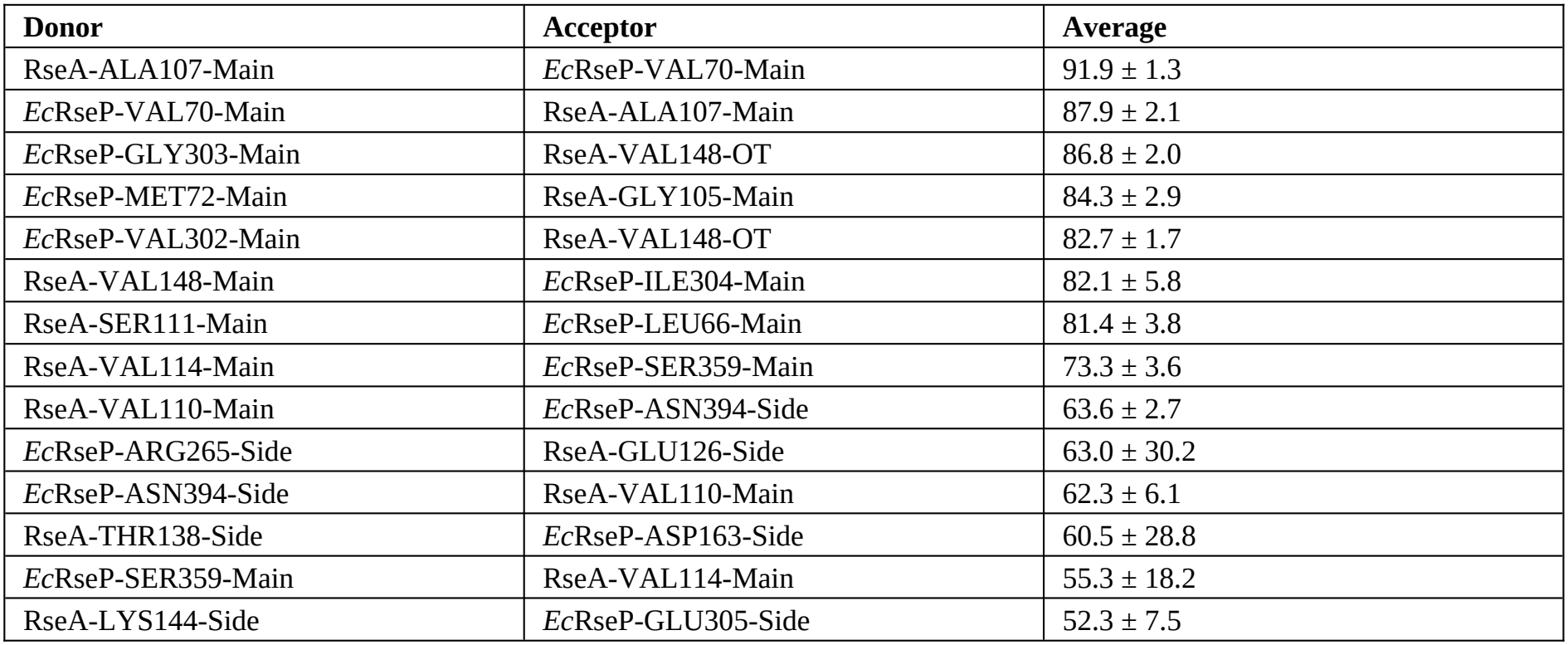
Hydrogen bonds between *Ec*RseP and RseA with mean occupancies of 50% or more. Values are the mean ± standard error over the three runs.

| **Donor** | **Acceptor** | **Average** |
|---|---|---|
| RseA-ALA107-Main | *Ec*RseP-VAL70-Main | 91.9 ± 1.3 |
| *Ec*RseP-VAL70-Main | RseA-ALA107-Main | 87.9 ± 2.1 |
| *Ec*RseP-GLY303-Main | RseA-VAL148-OT | 86.8 ± 2.0 |
| *Ec*RseP-MET72-Main | RseA-GLY105-Main | 84.3 ± 2.9 |
| *Ec*RseP-VAL302-Main | RseA-VAL148-OT | 82.7 ± 1.7 |
| RseA-VAL148-Main | *Ec*RseP-ILE304-Main | 82.1 ± 5.8 |
| RseA-SER111-Main | *Ec*RseP-LEU66-Main | 81.4 ± 3.8 |
| RseA-VAL114-Main | *Ec*RseP-SER359-Main | 73.3 ± 3.6 |
| RseA-VAL110-Main | *Ec*RseP-ASN394-Side | 63.6 ± 2.7 |
| *Ec*RseP-ARG265-Side | RseA-GLU126-Side | 63.0 ± 30.2 |
| *Ec*RseP-ASN394-Side | RseA-VAL110-Main | 62.3 ± 6.1 |
| RseA-THR138-Side | *Ec*RseP-ASP163-Side | 60.5 ± 28.8 |
| *Ec*RseP-SER359-Main | RseA-VAL114-Main | 55.3 ± 18.2 |
| RseA-LYS144-Side | *Ec*RseP-GLU305-Side | 52.3 ± 7.5 |

Hydrogen bonds near the cleavage site and the PCT loop involved residues implicated in substrate binding by previous structural and mutational studies. The substrate backbone formed an antiparallel β-sheet interaction with the MREβ edge strand, with equivalent residue pairings in both systems (Fig. 7C). The P2 residue paired with *Aa*RseP Val64 or *Ec*RseP Val70 (CyoE Phe2, 51.5%; RseA Ala107, 91.9% and 87.9% for the two hydrogen-bond directions). The P1′ residue paired with Gly62 or Gly68 (CyoE Ile4, 63.6%; RseA Cys109, 46.1% and 40.3%), and P3′ paired with Leu60 or Leu66 (CyoE Ala6, 31.2%; RseA Ser111, 81.4%). RseA Gly105 at P4 also formed a hydrogen bond with *Ec*RseP Met72 (84.3%). These interactions are consistent with the strand addition mechanism proposed from mutational analysis [12]. Batimastat similarly forms backbone hydrogen bonds with *Ec*RseP Leu66 [11], which interacts with RseA in the present model.

The conserved TM3 asparagine, Asn371 in *Aa*RseP and Asn394 in *Ec*RseP, formed hydrogen bonds in both donor–acceptor directions with the P2′ backbone (CyoE Ile5, 77.3% and 60.9%; RseA Val110, 63.6% and 62.3%; Fig. 7C). Substitutions at this conserved position reduce proteolytic activity, and the batimastat complex suggested that its side chain stabilizes the substrate backbone [11,14]. The corresponding interaction was maintained at the same substrate position in both simulated systems.

In region 2, substrate backbone hydrogen bonds formed with the PCT loop, with additional contacts from TM3 and PCT-H1 side chains (Fig. 7D). *Aa*RseP Gly336 paired with CyoE Thr8 at P5′ in both directions (85.5% and 63.9%), and the Leu10 amide at P7′ donated a hydrogen bond to Thr334 (84.9%). Gln366 on TM3 accepted a hydrogen bond from Ala9 (60.5%), and Thr321 on PCT-H1 donated one to Ser11 (64.1%). In *Ec*RseP–RseA, PCT loop Ser359 paired with RseA Val114 at P6′ in both directions (73.3% and 55.3%). TM3 Asn389 formed less persistent hydrogen bonds with Val116 and Ile115 (49.1% and 43.2%; Table S2). The *Aa*RseP interactions agree with the backbone contacts between substrate P4′–P7′ and Thr334–Gly336 observed in the cryo-EM model [14].

Hydrogen bonds also stabilized the substrate C terminus in the PDZ-C groove (Fig. 7E). In *Ec*RseP–RseA, the terminal carboxylate of Val148, generated by DegS cleavage, accepted hydrogen bonds from the backbone amides of Gly303 and Val302 (86.8% and 82.7%). The Val148 amide donated a hydrogen bond to the Ile304 carbonyl (82.1%), and the Lys144 side chain formed a hydrogen bond with Glu305 (52.3%). This arrangement resembles canonical PDZ ligand binding, in which backbone amides in the carboxylate-binding loop coordinate the terminal carboxylate and the ligand extends the domain β sheet. In *Aa*RseP– CyoE, the Ala28 carboxylate accepted hydrogen bonds from the backbone amides of Ile285, Leu287, and Gly286 (84.9%, 69.4%, and 60.5%), and the Ala28 amide donated one to the Leu287 carbonyl (77.2%). Trp242 and Arg250 side chains also formed hydrogen bonds with the Leu26 and His24 backbones, respectively (55.7% and 54.8%).

Although this segment is not included in the cryo-EM model, C-terminal binding has been characterized in an isolated *Ec*RseP PDZ-C domain fused to the RseA hexapeptide Gly143–Val148 (PDB ID: 3ID4) [33]. In that structure, the Val148 carboxylate accepts hydrogen bonds from backbone amides at positions 302– 304, and its amide donates a hydrogen bond to the Ile304 carbonyl. All four interactions were already present in the AF3 model, with donor–acceptor distances of 2.7–3.1 Å, and the corresponding C-terminal hydrogen bonds of *Aa*RseP–CyoE were likewise present before simulation (2.7–3.0 Å; Table S6). The Val302 and Gly303 interactions and the Val148-to-Ile304 interaction persisted during the simulations with the same donor–acceptor assignments, whereas the Ile304-amide-to-carboxylate hydrogen bond was infrequent (7.4%; Table S2). Ser146 and Pro147 formed negligible hydrogen bonds with *Ec*RseP; the only detected interaction, between Arg265 and the Pro147 backbone, had an occupancy of no more than 0.2% in each run. The isolated-domain structure likewise showed no contacts for these residues. In the models, however, Pro147 was within 4 Å of Ile304 in both the predicted and the minimized structures and remained in contact during the trajectories (Fig. 6B).

C-terminal recognition by *Aa*RseP has not been characterized experimentally. The modeled arrangement was nevertheless similar to that in *Ec*RseP: the substrate carboxylate interacted with a three-residue backbone segment, Ile285–Leu287, corresponding to Val302–Ile304 in *Ec*RseP. *Aa*RseP Trp242 contacted the substrate two residues before its C terminus, at a position analogous to Trp257 in the *Ec*RseP hydrophobic pocket.

### Substrate fluctuations depend on contact region and alignment reference

Substrate Cα RMSF values were calculated after alignment to the RseP TM region (Fig. 8A, B). Fluctuations were lowest around regions 1 and 2, remaining below 1 Å for CyoE residues 1–17 and at approximately 1 Å or less for RseA residues 105–117. Larger values occurred farther along the substrates, reaching approximately 3 Å near CyoE residue 24 and 5.4 Å near RseA residues 128–129. Values in region 3 were 2–3 Å.

**Figure 8.**
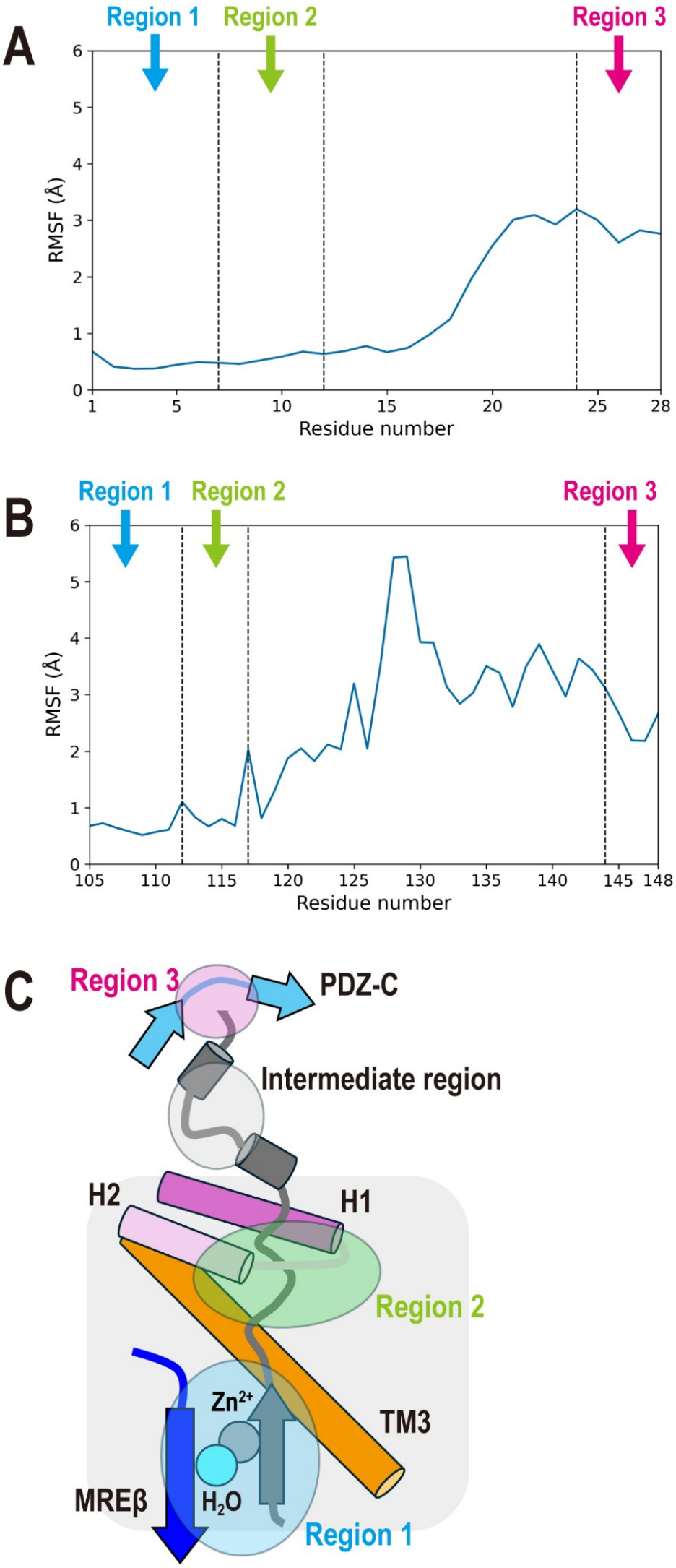
Substrate fluctuations and proposed binding mode. (A, B) Cα RMSF of CyoE and RseA, respectively, calculated from the combined trajectories after alignment to the RseP TM region. Dashed lines indicate region boundaries, and arrows indicate regions 1–3. (C) Schematic of the modeled binding mode. The substrate contacts the MREβ sheet and TM3 near the cleavage site (region 1), the PCT region (region 2), and PDZ-C at its C terminus (region 3). The segment between regions 2 and 3 shows greater conformational variation.

The low RMSF in region 1 partly reflects the zinc coordination restraints, including the restraint on the P1 carbonyl oxygen, and cannot be interpreted as an independent measure of substrate stability. Region 2 had similarly low RMSF without direct restraints, consistent with its persistent contacts and hydrogen bonds.

RMSF values for the intermediate region were higher in the combined trajectories than in individual runs, where they remained below approximately 2.5 Å for both substrates (Fig. S9). The combined values therefore reflect differences in mean conformation among runs as well as fluctuations within each run. This observation agrees with the run-dependent contacts and hydrogen bonds in this segment.

Region 3 RMSF depended strongly on the alignment reference. After alignment to the TM region, motion of the substrate C terminus included movement of PDZ-C relative to the membrane-embedded part of RseP (Fig. S9). Alignment to PDZ-C reduced the terminal-residue RMSF to 0.4 Å in *Aa*RseP–CyoE and 0.8 Å in *Ec*RseP–RseA, whereas residues toward the cleavage site showed larger RMSF (Fig. S10). These results indicate that the modeled C terminus remained locally stable in the PDZ-C groove while the domain moved relative to the TM region.

Together, the contact, hydrogen-bond, and RMSF analyses support a model with substrate interactions at the cleavage site, the PCT region, and the PDZ-C groove. The segment connecting the PCT region and PDZ-C showed greater conformational variation among trajectories (Fig. 8C).

## Discussion

### Comparison with structural and biochemical evidence

The predicted complexes can be assessed against the *Aa*RseP cryo-EM structure and biochemical data on substrate recognition. These comparisons support several aspects of the modeled binding mode.

The *Aa*RseP model reproduced the substrate backbone arrangement in the cryo-EM structure, including the P1 carbonyl orientation toward the zinc ion and the positions of P1′ beside Gly62 and P2′ beside Asn371. Because the sequence of the bound polypeptide could not be assigned from the cryo-EM density, and additional disordered residues may precede its visible N-terminal end, the CyoE residue at P1 could not be identified experimentally. The prediction places CyoE Ser3 at P1 and thus provides a plausible residue assignment for this complex; its agreement with the cryo-EM model holds under the assumption that the N-terminal residue of that model corresponds to the N terminus of the CyoE fragment. In both systems, the conserved TM3 asparagine formed hydrogen bonds with the P2′ backbone, consistent with the interaction proposed from the batimastat complex and the reduced activity of asparagine mutants [11]. *Aa*RseP PCT loop residues Thr334–Gly336 contacted the substrate segment identified in the cryo-EM structure [14]. Backbone pairing with the MREβ edge strand also agreed with the strand addition mechanism inferred from mutational analysis [12] and the batimastat–Leu66 interaction observed in the crystal structure [11].

The models are also consistent with cellular cross-linking results. Photoreactive substitutions at *Aa*RseP Thr321 on PCT-H1, Phe370 on TM3, and Tyr63 on the MREβ edge strand cross-link efficiently to substrates *in vivo* [14]. In the simulations, Thr321 formed a hydrogen bond with CyoE Ser11 with 64.1% occupancy. Gln366 and Asn371, near Phe370 on TM3, interacted with Ala9 and Ile5, while Gly62 and Val64 flanking Tyr63 formed backbone contacts with the substrate. In *Ec*RseP, Leu66, Gly68, Val70, and Met72 formed substrate backbone hydrogen bonds. The intervening Tyr69 and Lys71 positions cross-link to the substrate after cysteine substitution [12]. Their locations are compatible with substrate proximity, although the backbone hydrogen bonds involve the alternating residues of the strand. The conserved GFG motif region upstream of the MREβ loop also contributes to substrate binding in *Ec*RseP. Photoreactive substitutions at Phe44 and Gly45 cross-link to RseA, and a cysteine substituted for Gly45 forms a disulfide bond with a cysteine at RseA position 98 [34]. In the *Ec*RseP–RseA simulations, the Gly45 backbone formed hydrogen bonds with the Gln100 side chain of RseA, two residues from position 98, with mean occupancies of 49.3% and 24.1% depending on the donor–acceptor assignment (Table S2). The occupancy of the Gly45 backbone donor varied among runs (58.6%, 0%, and 89.4%), so this contact was not persistent in every run, but its location agrees with the cross-linking results. Together with the cross-links at the edge strand, these observations suggest that the MREβ sheet and the GFG motif region contact RseA along an extended segment, an interaction that merits consideration alongside the strand-addition model.

Both experimental RseP structures used for comparison were released after the reported AF3 structural training cutoff of 30 September 2021 [16]: the *Ec*RseP crystal structure in 2022 and the *Aa*RseP cryo-EM structure in 2025. The latter also lacks assigned substrate side chains. Agreement with these structures therefore supports the predicted binding geometry. The earlier isolated PDZ-C–peptide structure (PDB ID: 3ID4), however, predates the cutoff and cannot be treated as an independent post-cutoff validation of C-terminal recognition.

These comparisons support the models as plausible descriptions of the bound state before cleavage. Interactions not resolved experimentally, particularly those involving the periplasmic substrate segment, remain hypotheses for experimental testing.

### The PDZ-C groove and the substrate C terminus

The periplasmic PDZ tandem has been proposed to function as a size-exclusion filter. Removal of the RseA periplasmic domain by DegS permits access to RseP, whereas disruption or deletion of the tandem allows cleavage of full-length RseA [13,35].

Studies of the isolated domain suggested an additional role for PDZ-C in C-terminal recognition. Substitution of RseA Val148, exposed by DegS cleavage, abolished site-2 cleavage *in vitro*. A crystal structure of PDZ-C fused to RseA Gly143–Val148 showed the Val148 carboxylate bound by backbone amides at positions 302–304 [33]. In the same study, direct binding of Val148 to PDZ-C was not detected by isothermal titration calorimetry. The pocket accommodates a single hydrophobic C-terminal residue, compared with the three-residue recognition typical of canonical PDZ domains. The I304A substitution, which narrows the pocket, also impaired cleavage *in vitro*. These findings led to the proposal that PDZ-C recognition of the newly exposed C terminus enforces the order of the two proteolytic steps.

Subsequent cellular experiments did not support an essential role for this interaction. The I304A and I215A substitutions, deletion of PDZ-N and/or PDZ-C, and substitutions at RseA position 148 did not critically affect cleavage *in vivo*. Strains carrying chromosomal PDZ-domain deletions or an altered Val148 grew normally and retained nearly normal stress-induced σ^E^ activation [36]. The inhibitory effects of Val148 and PDZ ligand-binding-site substitutions observed *in vitro* [33] were reproduced only under detergent-solubilized conditions, in which purified RseP was incubated with solubilized membrane fractions containing the model substrate, similar to those of the earlier *in vitro* assay [36]. These results suggest that C-terminal recognition makes, at most, a limited contribution to RseA cleavage under the cellular conditions tested. The difference between detergent-solubilized and cellular experiments may reflect the confinement of the enzyme and substrate to the two-dimensional plane of the membrane in cells, compared with their free movement in three dimensions under detergent-solubilized conditions, which would alter the probability of enzyme–substrate contact [36].

These cellular results do not exclude binding of the substrate C terminus to PDZ-C; rather, they indicate that such binding, if it occurs, is not required for efficient cleavage [36]. The present models address the structural question of whether such binding is possible, not its functional contribution. AF3 placed the free substrate C terminus in the PDZ-C groove, and in *Ec*RseP–RseA the principal hydrogen bonds observed in the isolated-domain structure were already present in the predicted model and persisted in all three runs.

After alignment to PDZ-C, the substrate terminal residue had an RMSF below 1 Å in both systems (Fig. S10), consistent with the high occupancies of its hydrogen bonds. These results suggest that RseP PDZ-C, like canonical PDZ domains, can stably hold a peptide C terminus with the scissile bond restrained near the catalytic zinc.

This local stability is compatible with the limited functional contribution observed *in vivo* [36]. A contact that persists for 100 ns need not appreciably affect cleavage kinetics, and the simulations did not sample competing binding modes or association from solution. The PDZ-C groove may accommodate the site-1 product without this contact being required for cleavage. Moreover, the periplasmic segment between the PCT region and the C terminus did not form consistent contacts with RseP (Fig. 6), suggesting that C-terminal binding is unlikely to determine the position of the cleavage site, which lies approximately forty residues upstream in RseA. This position is more plausibly defined by contacts at the active site and the PCT region.

The analogous *Aa*RseP arrangement lacks direct experimental support. The terminal carboxylate of the CyoE fragment contacts Ile285–Leu287, corresponding to *Ec*RseP Val302–Ile304, and Trp242 contacts the substrate two residues before the C terminus, as does *Ec*RseP Trp257. CyoE is not a physiological *Aa*RseP substrate. The model therefore suggests only that the *Aa*RseP PDZ-C groove can accommodate a substrate C terminus. A previous structural study indicated that the PDZ-C groove of *Aa*RseP, like that of *Ec*RseP, can accommodate only a single C-terminal residue [13], so a similar mode of C-terminal binding is plausible for *Aa*RseP and was also predicted here.

### Spatial distribution of substrate contacts

The models contain three spatially separated substrate-contact regions: the cleavage-site segment bound to the MREβ sheet and conserved asparagine, the segment contacting the PCT loop and TM3, and the C terminus bound to PDZ-C. The intervening periplasmic segment formed fewer contacts, which varied among runs. Its higher combined RMSF mainly reflected differences in conformation among trajectories.

This distribution is compatible with the substrate threading geometry observed in the cryo-EM structure. Contacts at the active site and PCT region may position the cleavage segment while allowing conformational variation farther toward the substrate C terminus. Predominantly backbone-mediated recognition at these sites could accommodate substrates with little sequence similarity. The simulations examine the bound complexes, however, and do not establish the entry pathway or a requirement for simultaneous binding at all three regions. Such a requirement may differ among substrates. Some of the small membrane proteins identified as *Ec*RseP substrates [9], such as YkgR and YshB, appear to have periplasmic regions of only about one residue, which would make region 3 binding to PDZ-C structurally difficult; for these substrates, binding at regions 1 and 2 may be sufficient.

PCT-H1 may also contribute to substrate positioning. This amphipathic helix follows PDZ-C and lies along the periplasmic membrane surface. It is required for enzyme stability and activity, cross-links to DegS-cleaved RseA, and contributes to exclusion of full-length RseA [37]. These findings suggest a role in positioning the PDZ tandem and substrate. In the *Aa*RseP–CyoE simulations, Thr321 on PCT-H1 directly contacted region 2 through a hydrogen bond with Ser11, with a mean occupancy of 64.1 ± 1.1% across the three runs. In *Ec*RseP, pBPA at Thr341 on PCT-H1 also cross-links to RseA [37]. In the *Ec*RseP–RseA simulations, PCT-H1 residues around Leu340–Leu348 contacted RseA Ile115 and Val116 in region 2 (Fig. 6B).

### Shared and system-specific features of substrate accommodation

The two systems shared contacts involving the MREβ sheet, conserved TM3 asparagine, PCT loop, and PDZ-C groove. Near the active site, corresponding protease residues recognized the same substrate positions: P2, P1′, and P3′ paired with *Aa*RseP Val64/*Ec*RseP Val70, Gly62/Gly68, and Leu60/Leu66, respectively, while P2′ contacted the conserved asparagine. The boundaries of the contact regions also occurred at corresponding positions relative to the scissile bond.

Interactions differed more farther from the active site. The PCT loop contacted P5′ and P7′ in *Aa*RseP but P6′ in *Ec*RseP, and the contributions of TM3 and PCT-H1 side chains differed. Hydrogen-bond occupancies and intermediate-segment contacts were also system-dependent. These results suggest a shared structural framework for substrate accommodation with variation in individual contacts. Whether such variation determines substrate preference requires comparison with additional substrates and non-substrates. Substrate diversity and the basis of specific recognition are likely to be central questions for the next stage of RseP research.

### Considerations for complex prediction

The predictions identify several considerations for modeling RseP–substrate complexes.

Including σ^E^ was necessary to obtain an RseA active-site pose consistent with cleavage under the conditions examined. Without σ^E^, the cleavage-site segment was helical and 10.5 Å from the zinc ion. With σ^E^, it adopted an extended conformation, with the P1 carbonyl oxygen within 3 Å of the metal. This difference suggests that a physiological partner can influence the predicted binding mode indirectly by restricting substrate conformations, even when it binds far from the catalytic site.

An explicit input water molecule was positioned between the zinc ion and catalytic glutamate in both systems without positional restraints. As with C-terminal binding to PDZ-C, this placement may reflect water positions in zinc metalloprotease structures included in the AF3 training data rather than an independent prediction. Including this water provided a plausible starting arrangement for the catalytic nucleophile without manual placement before simulation. The overall models changed little, although the P1 carbonyl oxygen was farther from the metal when water was included (Fig. S5). The subsequent approach of this oxygen during minimization indicates that further local relaxation was needed before production simulations. A recent de novo design study of zinc metalloproteases reported that including an explicit zinc-coordinated water in AlphaFold 3 models of the enzyme–substrate complex discriminated productive from non-productive substrate poses that were indistinguishable without it, and markedly improved the experimental success rate of the selected designs [38]. Although that work concerned designed soluble enzymes, the active site is comparable to that of RseP in its zinc ligands and water-activating glutamate, supporting the inclusion of an explicit catalytic water in the present predictions.

### Limitations

Several limitations affect interpretation of these models.

All production runs started from predicted bound complexes and therefore tested the persistence of initial contacts rather than their formation. The three runs of each system also started from the same predicted pose. This limitation is particularly relevant to C-terminal binding in the PDZ-C groove, where substrate prediction confidence was low; agreement near the active site therefore does not provide equivalent support for the modeled PDZ-C contacts or intermediate region. In addition, the PDZ tandem was positioned differently relative to the TM region from that in the experimental structures (Table S4), so the modeled PDZ-C contacts were sampled in a domain arrangement that differs from those structures. The PDZ arrangement also varies between the two *Aa*RseP cryo-EM structures, but the deviation of PDZ-C in the models exceeded this variation. Zinc coordination restraints, including a restraint on the P1 carbonyl oxygen, maintained the substrate position at the active site during production. The carbonyl approached the zinc without a distance restraint during minimization, but its persistence during production is not independent evidence of active-site stability. PCT loop and PDZ-C contacts were not directly restrained, although they were sampled within a complex whose active-site geometry was restrained. Sampling was limited to three 100 ns runs per system. Run-dependent conformations of the intermediate region indicate incomplete convergence in this region. The single-component POPE membrane also simplifies the *E. coli* inner membrane, despite phosphatidylethanolamine being its major phospholipid [27].

The biological contexts of the two substrates differ. RseA is a physiological *Ec*RseP substrate, and Val148 is the terminus generated by site-1 cleavage. The CyoE fragment originated from the expression host and is not a physiological *Aa*RseP substrate. The proposed PDZ-C interaction therefore has a clearer biological context in *Ec*RseP–RseA.

The modeled *Aa*RseP and *Ec*RseP sequences retained short C-terminal remnants of the expression constructs. These residues extended the TM4 C-terminal helix and did not contact the substrate, and the predicted TM helices aligned closely with the experimental structures (Fig. S2).

## Conclusion

AF3 predictions and membrane MD simulations yielded models of *Aa*RseP–CyoE and *Ec*RseP–RseA with explicit substrate side chains. The *Aa*RseP model reproduced the substrate backbone arrangement in the cryo-EM structure and identified the substrate residues at the cleavage site, which the cryo-EM density did not determine. Both systems maintained backbone interactions with the MREβ edge strand, conserved TM3 asparagine, and PCT loop that are consistent with previous experimental findings.

The models also accommodated the substrate C terminus in the PDZ-C groove while the scissile bond was maintained near the catalytic zinc. In *Ec*RseP–RseA, the principal C-terminal hydrogen bonds matched those observed in the isolated PDZ-C–peptide structure. These hydrogen bonds were already present in the AF3 model and persisted during the simulations. This result supports the local stability of the modeled arrangement but does not establish a contribution to cleavage. Because the segment between the PCT region and PDZ-C did not form consistent contacts, C-terminal binding is unlikely to determine the position of the cleavage site. Such a contribution was limited under previously tested cellular conditions.

Across both systems, substrate contacts were localized at the cleavage site, the PCT region, and the PDZ-C groove. The connecting periplasmic segment adopted different conformations among runs. These results suggest a shared framework of backbone-mediated substrate recognition with more variable contacts away from the active site. Binding free-energy calculations, additional conformational sampling, and experimental tests of the predicted contacts are needed to assess the functional significance of this arrangement.

## Author contributions

M.In. constructed the membrane systems, performed the MD simulations, analyzed the trajectories, and prepared the figures. R.T. conducted the AF3 predictions and performed the initial simulations and analyses. H.O. assisted with the AF3 calculations. T.E. and T.Y. assisted with the MD simulations. Y.H., T.N., and Y.A. contributed experimental and structural expertise on RseP. M.Ik. conceived and supervised the study. M.In., R.T., and M.Ik. wrote the manuscript. All authors discussed the results and reviewed and approved the final manuscript.

## Data availability

The AF3 models, CHARMM-GUI input files, simulation parameters, and trajectories have been deposited in BSM-Arc (https://bsma.pdbj.org/) under accession BSM00117 (https://bsma.pdbj.org/entry/117). Experimental structures used for comparison are available from the Protein Data Bank under accession codes 7W6X, 9J83, and 3ID4.

## Acknowledgements

This research was supported by AMED under grant numbers JP26ama121023 (Basis for Supporting Innovative Drug Discovery and Life Science Research (BINDS)) and JP26fk0310525 (M.Ik.). This work was also supported by JST SPRING, Japan Grant Number JPMJSP2179 (H.O.), and by JSPS KAKENHI Grant Numbers JP25K09565 (Y.H.) and JP22H02561/JP23K23825 (T.N.).

The computations were performed using the computational resources of the Graduate School of Medical Life Science, Yokohama City University.

Generative AI tools (Claude, Anthropic; ChatGPT, OpenAI) were used to assist with drafting and English-language editing. The authors reviewed and verified the manuscript and take full responsibility for its content. No figures were generated using AI.

