## Supporting Information for "Modeling the substrate binding mode of the intramembrane protease RseP using AlphaFold 3 and molecular dynamics simulations"


#### Supplementary Figures

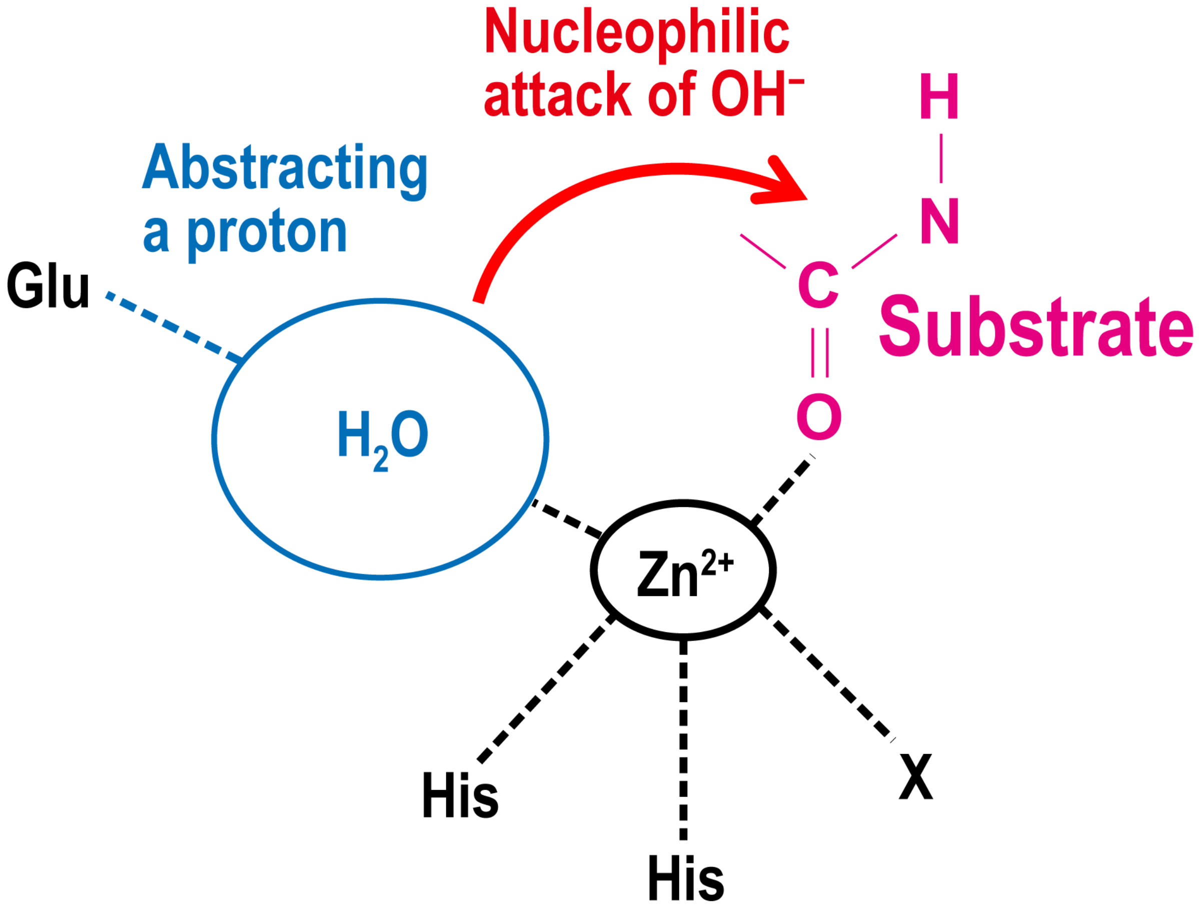


**Figure S1.** Coordination geometry of zinc metalloproteases, shown schematically.

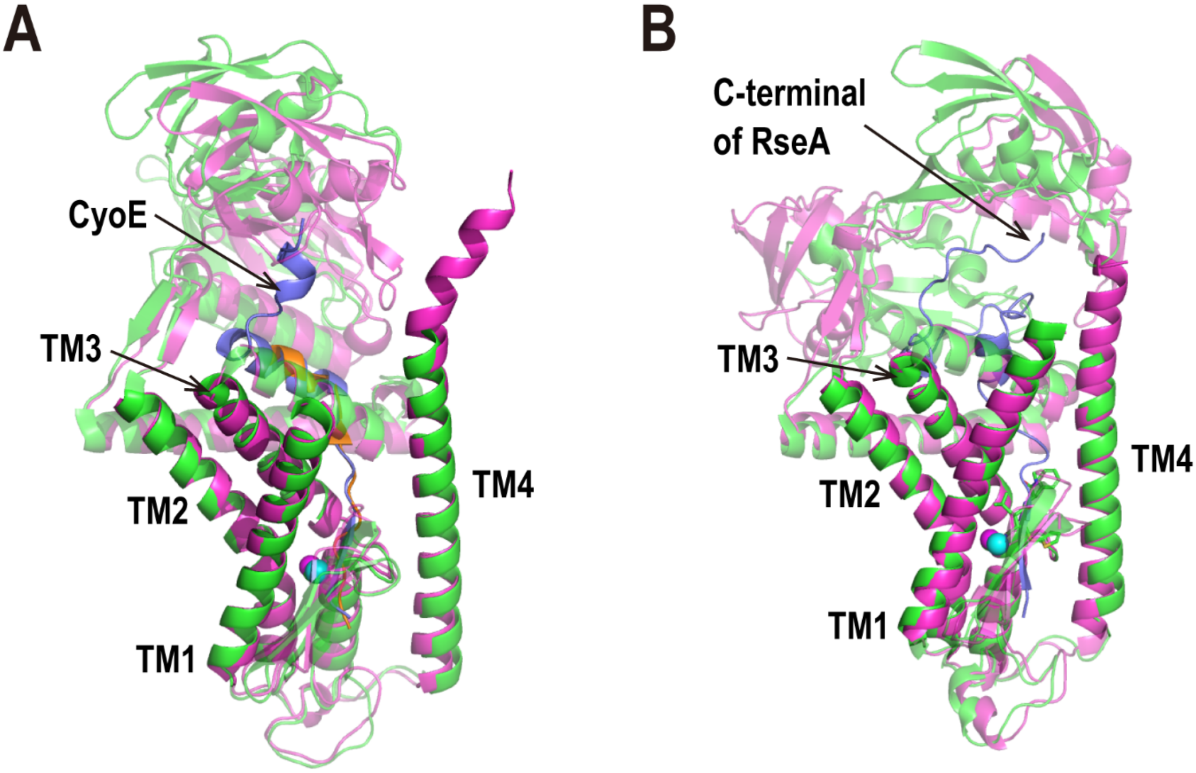


**Figure S2.** The C-terminal residues of the expression constructs. The predicted structures (magenta) superposed on the experimental structures (green) for (A) *Aa*RseP–CyoE against [PDB ID: 9J83] and (B) *Ec*RseP–RseA against [PDB ID: 7W6X]. The construct residues extend the C-terminal helix of TM4 and make no contact with the substrate.

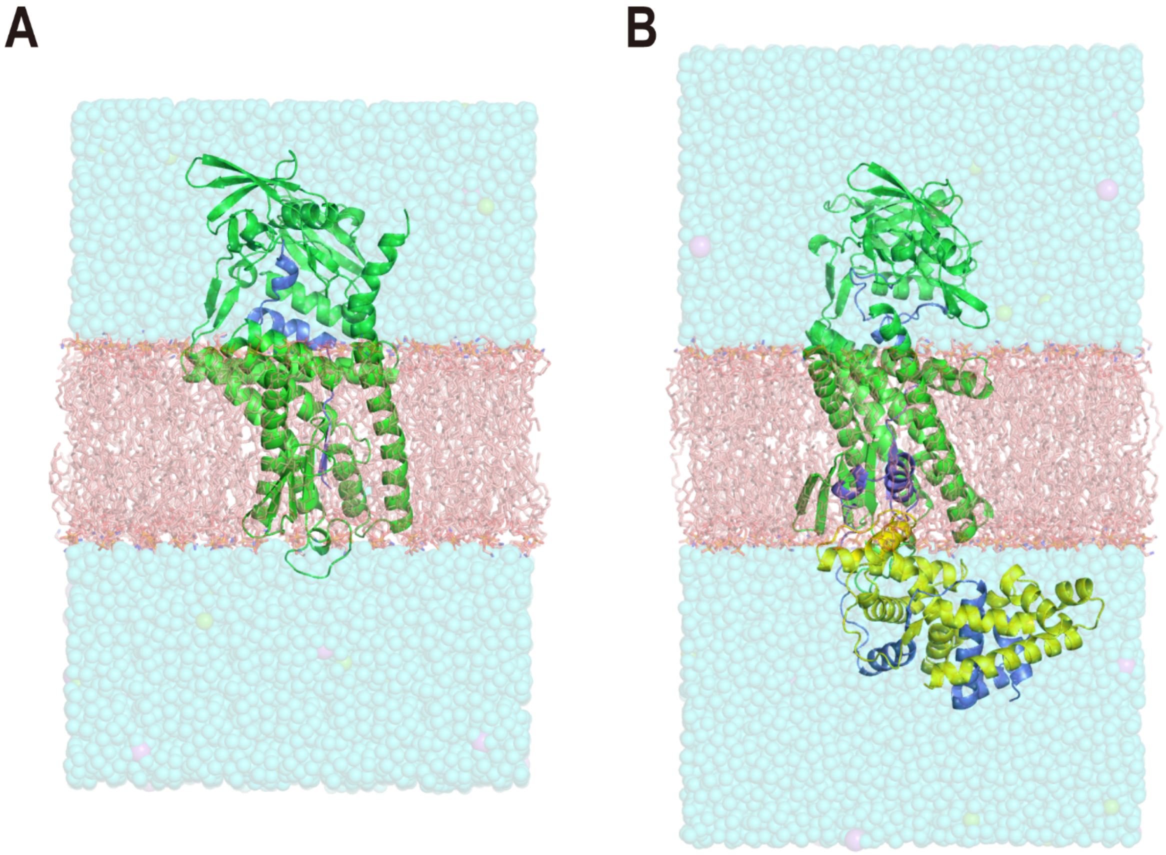


**Figure S3.** The membrane systems used for the simulations, built with CHARMM-GUI from the models positioned on the PDBTM membrane boundaries: (A) *Aa*RseP–CyoE, (B) *Ec*RseP–RseA–$\sigma^E$. POPE is shown as lines, water as spheres, and the ions as larger spheres.

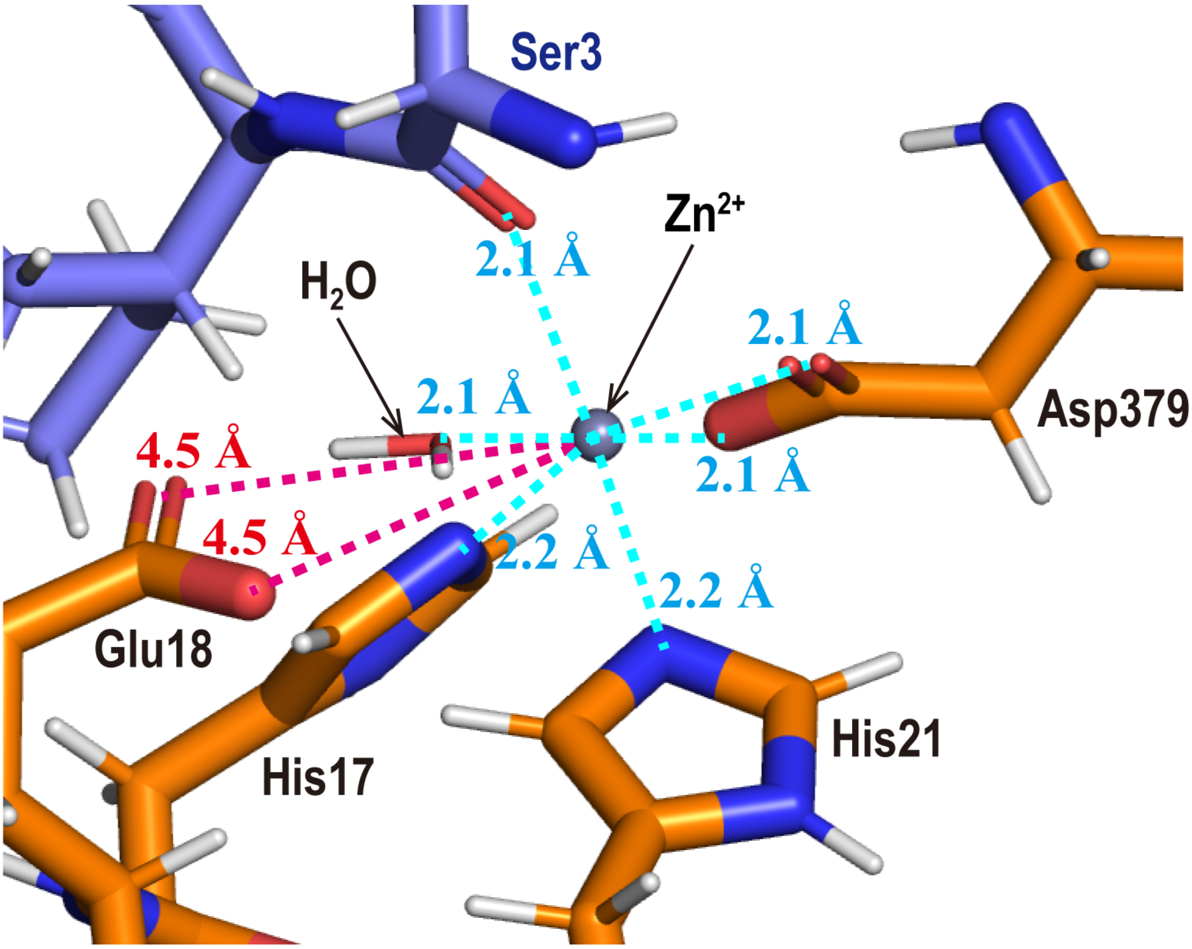


**Figure S4.** The distance restraints applied to the zinc coordination, shown for *Aa*RseP–CyoE; the same scheme was used for *Ec*RseP–RseA. Flat-bottomed restraints are in cyan and flat-bottomed upper-wall restraints in magenta. The reference distances are listed in Table S3.

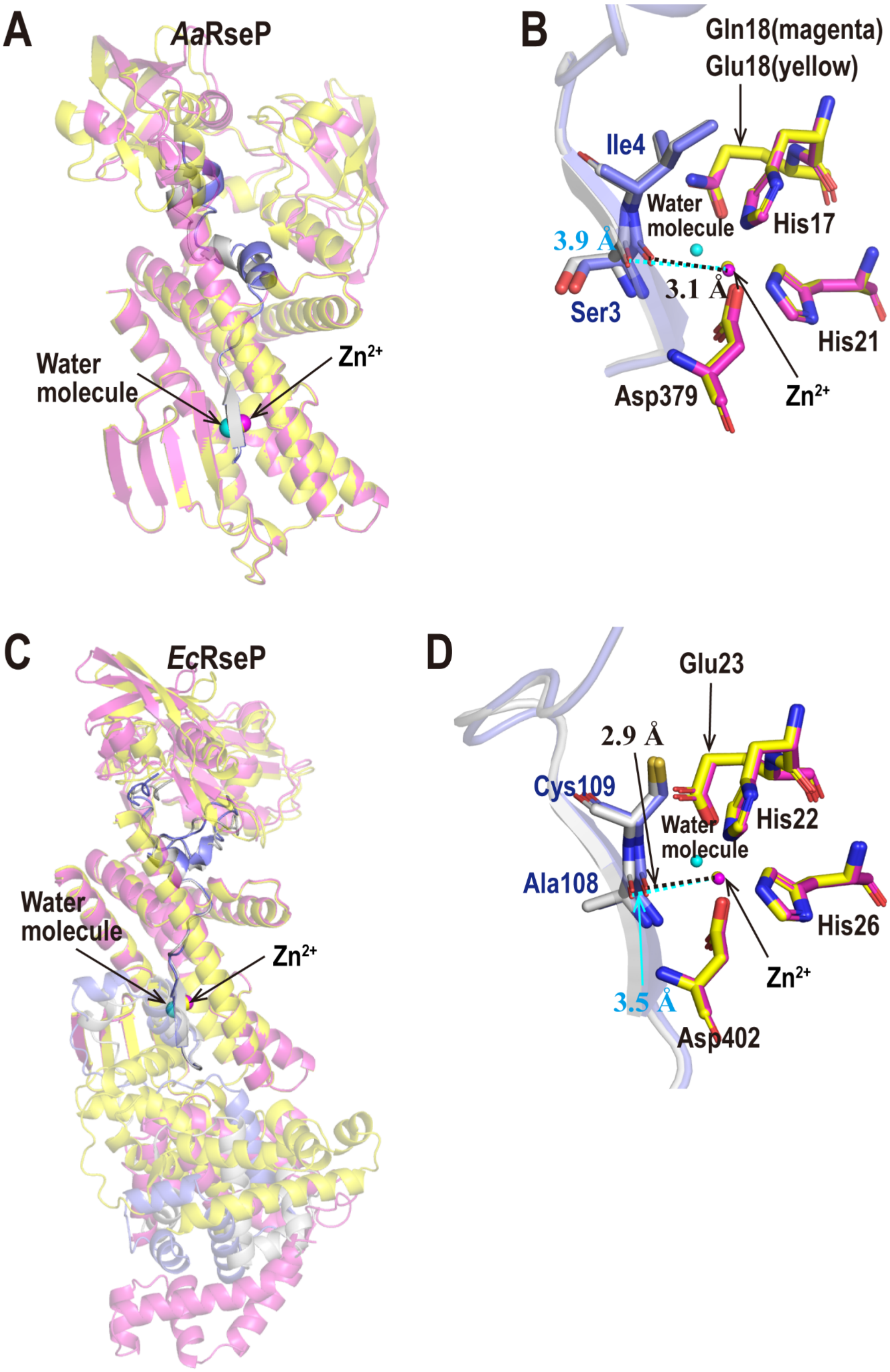


**Figure S5.** Effect of the input conditions on the predicted structures. (A, B) *Aa*RseP–CyoE predicted for the active-site mutant E18Q without a water molecule (magenta, substrate blue) and for the wild type with a water molecule (yellow, substrate white), superposed; (B) is the active site of (A). (C, D) *Ec*RseP–RseA predicted without (magenta, substrate blue) and with (yellow, substrate white) a water molecule; (D) is the active site of (C). Reverting the mutation and supplying the water leave the structures essentially unchanged; at the active site, the carbonyl oxygen of the P1 residue lies farther from the zinc ion in the wild type with water, at 3.9 versus 3.1 Å in *Aa*RseP–CyoE (3.7 Å in the wild type without water, not shown) and 3.5 versus 2.9 Å in *Ec*RseP–RseA.

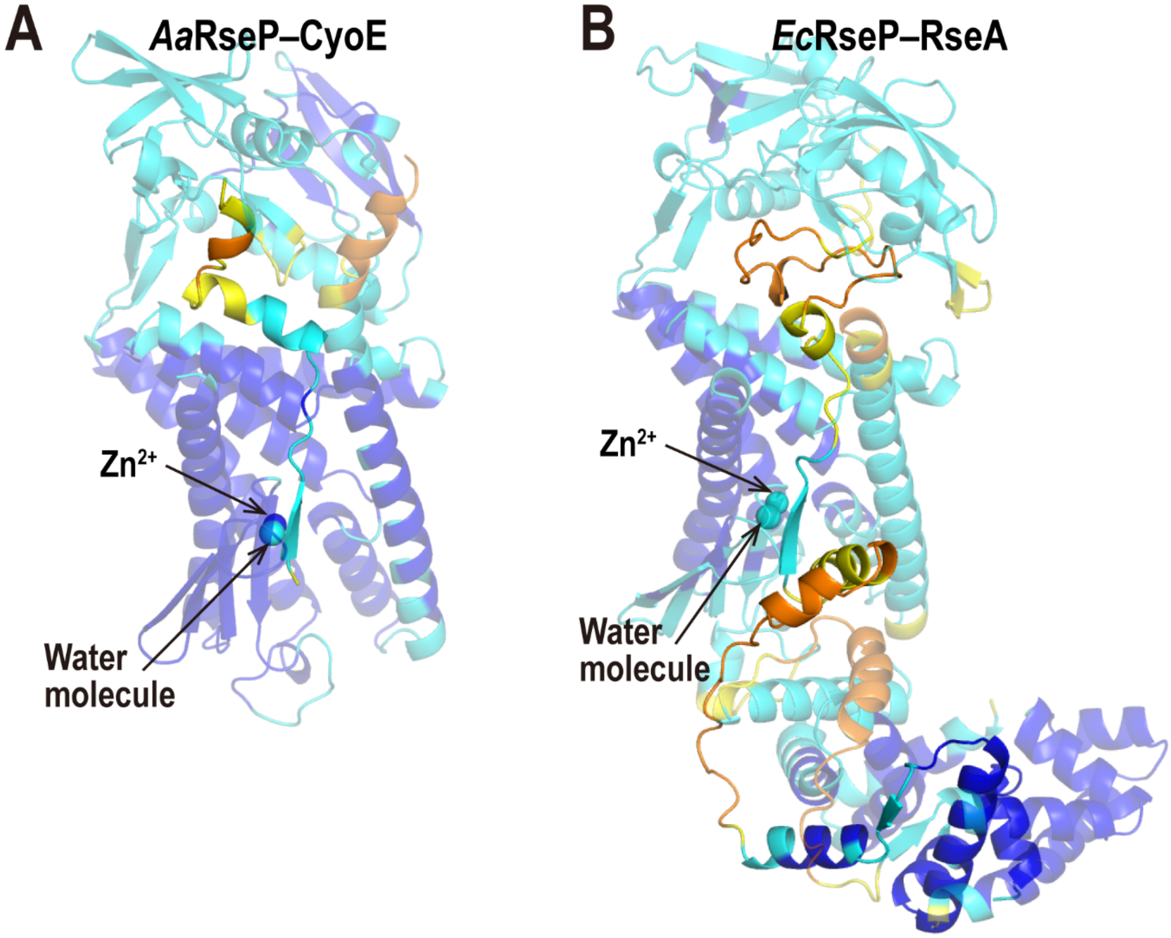


**Figure S6.** Confidence of the predicted structures used for the simulations. (A) *Aa*RseP–CyoE (wild type, with water) and (B) *Ec*RseP–RseA (with $\sigma^E$ and water), colored by the pLDDT of each $C\alpha$ atom: blue, pLDDT > 90; cyan, 70 < pLDDT < 90; yellow, 50 < pLDDT < 70; orange, pLDDT < 50. The substrate is shown in a thicker representation. The segment around the cleavage site is predicted confidently in both systems, whereas the periplasmic portion of the substrate is not. Mean substrate pLDDT values are 65 for CyoE and 84 for RseA; the higher mean for RseA largely reflects its well-predicted cytoplasmic complex with $\sigma^E$ rather than higher confidence in the periplasmic segment.

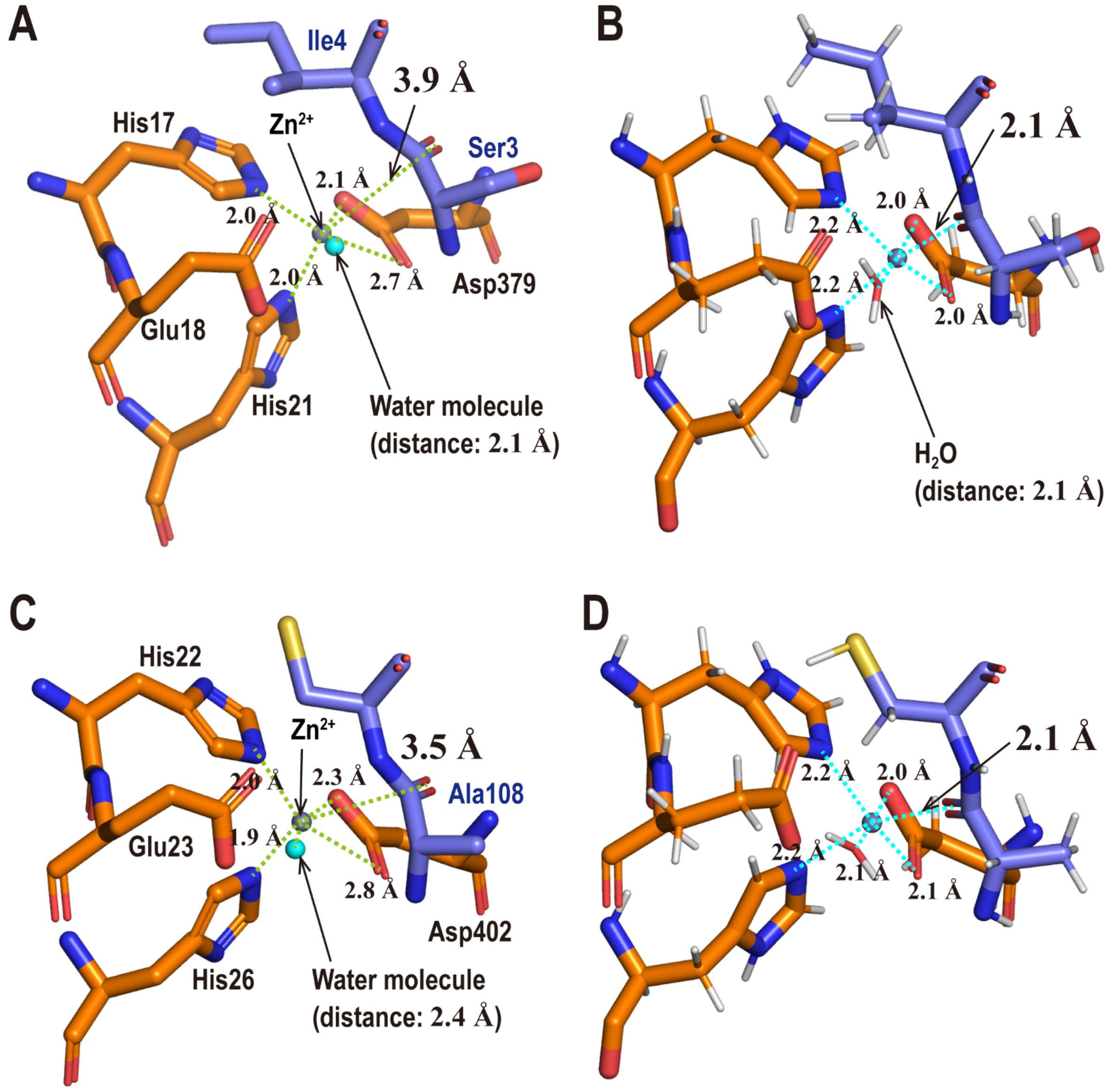


**Figure S7.** The active site before and after energy minimization. (A, B) *Aa*RseP–CyoE and (C, D) *Ec*RseP–RseA, in the AlphaFold 3 model (A, C) and after minimization in the membrane (B, D). The carbonyl oxygen of the P1 residue lies 3.9 Å (CyoE Ser3) and 3.5 Å (RseA Ala108) from the zinc ion in the predicted models and 2.1 Å in both after minimization.

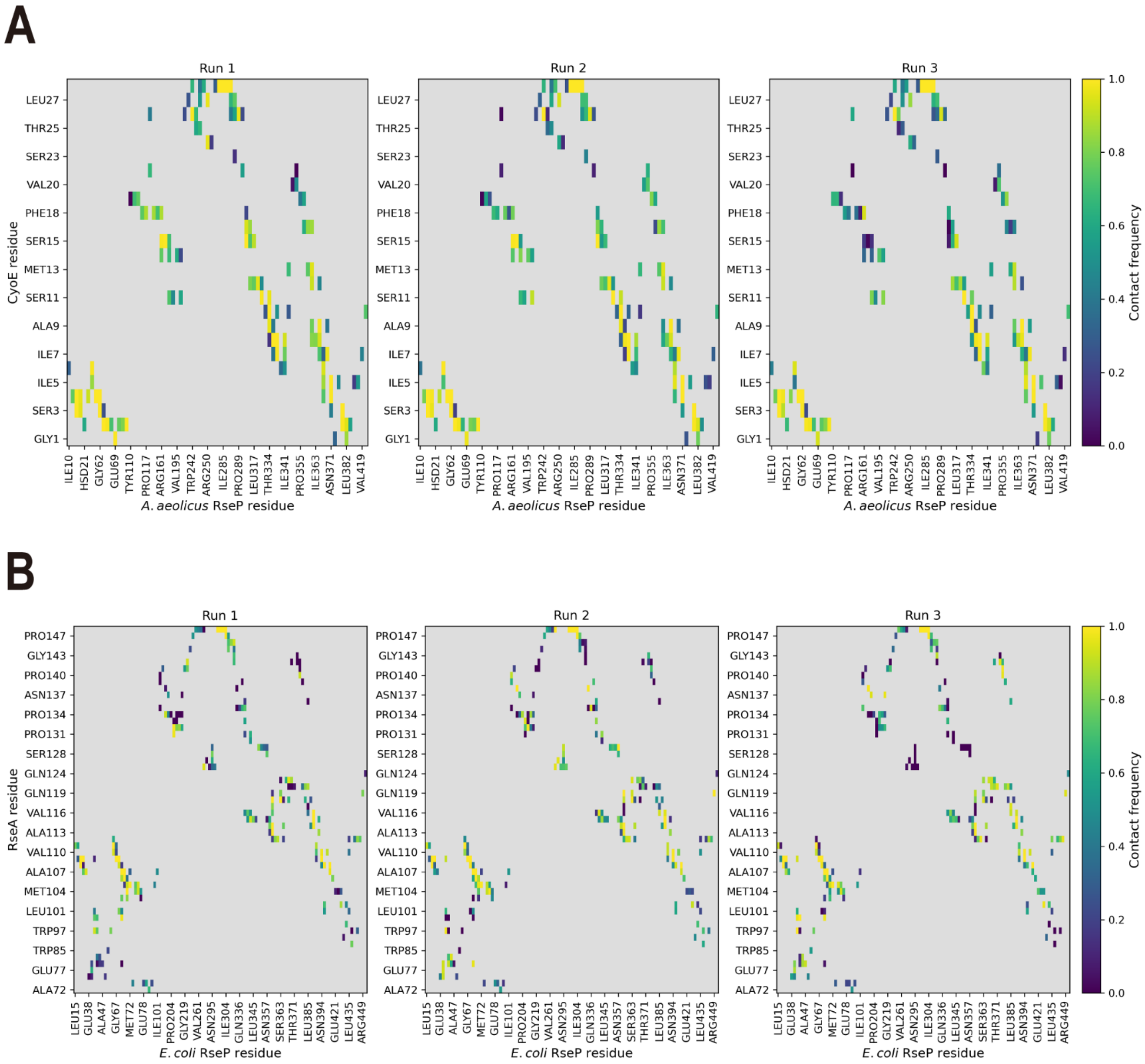


**Figure S8.** Contact frequencies calculated for each run separately: (A) *Aa*RseP–CyoE and (B) *Ec*RseP–RseA, runs 1 to 3.

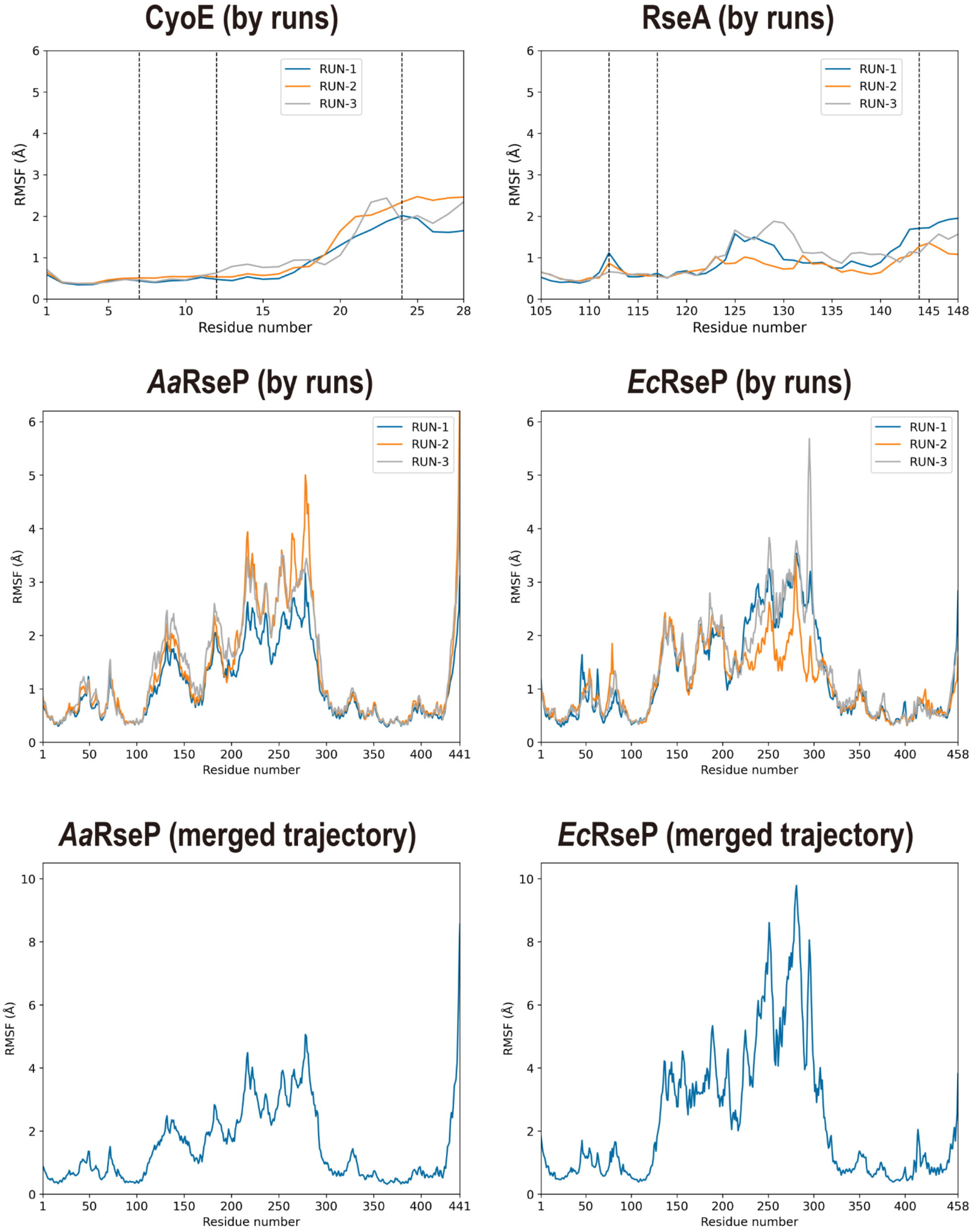



**Figure S9.** RMSF calculated for each run separately. Top: the substrates CyoE and RseA. Middle: the proteases *Aa*RseP and *Ec*RseP. Bottom: the proteases over the three combined trajectories, for comparison.

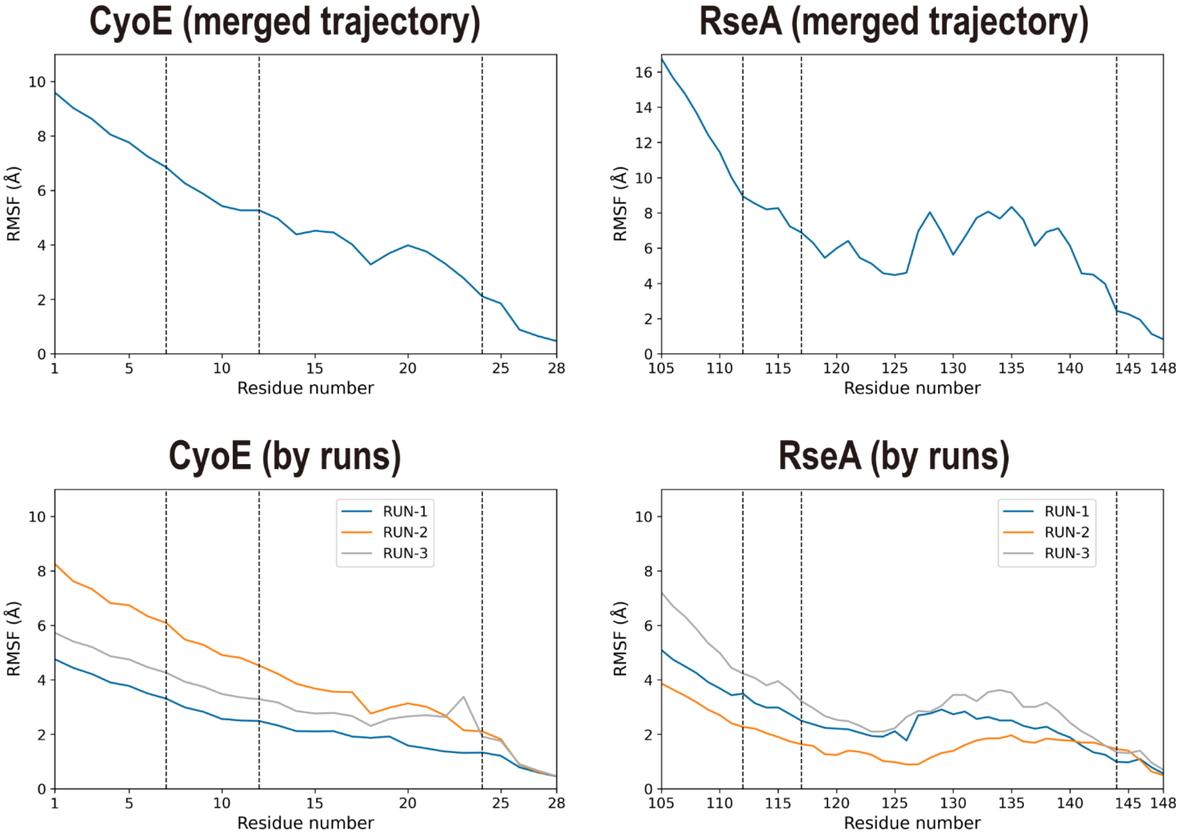



**Figure S10.** RMSF of the substrates with the frames superposed on PDZ-C instead of on the transmembrane region, for the three combined trajectories (top) and for each run separately (bottom). The C-terminal residue fluctuates by less than 1 Å in both systems, and the fluctuation rises monotonically towards the cleavage-site end of the chain. Dashed lines mark the region boundaries as in Fig. 8.

### Supplementary Tables

**Table S1.** Composition of the simulation systems.

| | ***Aa*RseP–CyoE–Zn–water** | ***Ec*RseP–RseA–sigmaE–Zn–water** |
| --- | --- | --- |
| POPE molecules | 225 | 223 |
| Water molecules | 21,150 | 26,887 |
| Na+ ions | 56 | 80 |
| Cl- ions | 71 | 71 |
| Total atoms | 99,297 | 121,231 |
| Box size (Å3) | 89 x 89 x 132 | 90 x 90 x 157 |

**Table S2.** All intermolecular hydrogen bonds between RseP and the substrate, with the occupancy of each in the three individual runs. Bonds with mean occupancies below 5% are omitted.

#### *Aa*RseP–CyoE

| Donor | Acceptor | RUN-1 | RUN-2 | RUN-3 | Average |
| --- | --- | --- | --- | --- | --- |
| *Aa*RseP-GLY336-Main | CyoE-THR8-Main | 88.4 | 86.6 | 81.4 | 85.5 ± 2.1 |
| *Aa*RseP-ILE285-Main | CyoE-ALA28-OT | 82.8 | 87.8 | 84.2 | 84.9 ± 1.5 |
| CyoE-LEU10-Main | *Aa*RseP-THR334-Main | 86.0 | 89.8 | 78.8 | 84.9 ± 3.2 |
| *Aa*RseP-ASN371-Side | CyoE-ILE5-Main | 78.6 | 72.2 | 81.2 | 77.3 ± 2.7 |
| CyoE-ALA28-Main | *Aa*RseP-LEU287-Main | 80.0 | 77.4 | 74.2 | 77.2 ± 1.7 |
| *Aa*RseP-LEU287-Main | CyoE-ALA28-OT | 71.4 | 73.8 | 63.0 | 69.4 ± 3.3 |
| CyoE-SER15-Side | *Aa*RseP-ASP162-Side | 96.6 | 97.0 | 1.0 | 64.9 ± 31.9 |
| CyoE-SER11-Side | *Aa*RseP-THR321-Side | 62.8 | 63.2 | 66.2 | 64.1 ± 1.1 |
| CyoE-THR8-Main | *Aa*RseP-GLY336-Main | 54.0 | 68.0 | 69.6 | 63.9 ± 5.0 |
| CyoE-ILE4-Main | *Aa*RseP-GLY62-Main | 61.0 | 59.8 | 70.0 | 63.6 ± 3.2 |
| CyoE-ILE5-Main | *Aa*RseP-ASN371-Side | 51.4 | 57.8 | 73.6 | 60.9 ± 6.6 |
| *Aa*RseP-GLY286-Main | CyoE-ALA28-OT | 63.2 | 53.4 | 65.0 | 60.5 ± 3.6 |
| CyoE-ALA9-Main | *Aa*RseP-GLN366-Side | 43.0 | 58.8 | 79.6 | 60.5 ± 10.6 |
| *Aa*RseP-TRP242-Side | CyoE-LEU26-Main | 51.8 | 54.2 | 61.0 | 55.7 ± 2.8 |
| *Aa*RseP-ARG250-Side | CyoE-HSD24-Main | 77.6 | 42.6 | 44.2 | 54.8 ± 11.4 |
| *Aa*RseP-ARG310-Side | CyoE-SER15-Main | 89.8 | 74.0 | 0.0 | 54.6 ± 27.7 |
| *Aa*RseP-VAL64-Main | CyoE-PHE2-Main | 58.4 | 39.8 | 56.2 | 51.5 ± 5.9 |
| CyoE-GLY1-Main | *Aa*RseP-GLU69-Side | 42.0 | 46.8 | 51.6 | 46.8 ± 2.8 |
| *Aa*RseP-ARG310-Side | CyoE-SER15-Side | 59.2 | 66.8 | 0.0 | 42.0 ± 21.1 |
| *Aa*RseP-ARG250-Side | CyoE-LEU27-Main | 42.0 | 40.4 | 35.2 | 39.2 ± 2.1 |
| CyoE-ALA6-Main | *Aa*RseP-LEU60-Main | 38.8 | 32.2 | 22.6 | 31.2 ± 4.7 |
| *Aa*RseP-GLY62-Main | CyoE-ILE4-Main | 26.4 | 25.8 | 38.4 | 30.2 ± 4.1 |
| CyoE-SER3-Main | *Aa*RseP-ASP379-Side | 5.6 | 9.8 | 8.2 | 7.9 ± 1.2 |
| *Aa*RseP-SER351-Side | CyoE-ASP22-Side | 0.0 | 0.0 | 18.4 | 6.1 ± 6.1 |

#### *Ec*RseP–RseA

| Donor | Acceptor | RUN-1 | RUN-2 | RUN-3 | Average |
| --- | --- | --- | --- | --- | --- |
| RseA-ALA107-Main | *Ec*RseP-VAL70-Main | 90.2 | 94.4 | 91.0 | 91.9 ± 1.3 |
| *Ec*RseP-VAL70-Main | RseA-ALA107-Main | 83.8 | 90.8 | 89.0 | 87.9 ± 2.1 |
| *Ec*RseP-GLY303- | RseA-VAL148- | 90.8 | 84.8 | 84.8 | 86.8 ± 2.0 |

| **Donor** | **Acceptor** | **RUN-1** | **RUN-2** | **RUN-3** | **Average** |
|---|---|---|---|---|---|
| Main | OT | | | | |
| *Ec*RseP-MET72-Main | RseA-GLY105-Main | 80.4 | 82.6 | 90.0 | 84.3 ± 2.9 |
| *Ec*RseP-VAL302-Main | RseA-VAL148-OT | 82.2 | 80.0 | 85.8 | 82.7 ± 1.7 |
| RseA-VAL148-Main | *Ec*RseP-ILE304-Main | 79.2 | 93.2 | 73.8 | 82.1 ± 5.8 |
| RseA-SER111-Main | *Ec*RseP-LEU66-Main | 85.8 | 84.6 | 73.8 | 81.4 ± 3.8 |
| RseA-VAL114-Main | *Ec*RseP-SER359-Main | 66.4 | 75.2 | 78.4 | 73.3 ± 3.6 |
| RseA-VAL110-Main | *Ec*RseP-ASN394-Side | 67.6 | 58.4 | 64.8 | 63.6 ± 2.7 |
| *Ec*RseP-ARG265-Side | RseA-GLU126-Side | 92.0 | 94.4 | 2.6 | 63.0 ± 30.2 |
| *Ec*RseP-ASN394-Side | RseA-VAL110-Main | 50.2 | 67.2 | 69.6 | 62.3 ± 6.1 |
| RseA-THR138-Side | *Ec*RseP-ASP163-Side | 3.0 | 91.4 | 87.2 | 60.5 ± 28.8 |
| *Ec*RseP-SER359-Main | RseA-VAL114-Main | 19.4 | 78.6 | 67.8 | 55.3 ± 18.2 |
| RseA-LYS144-Side | *Ec*RseP-GLU305-Side | 61.6 | 37.4 | 57.8 | 52.3 ± 7.5 |
| *Ec*RseP-GLY45-Main | RseA-GLN100-Side | 58.6 | 0.0 | 89.4 | 49.3 ± 26.2 |
| *Ec*RseP-ARG39-Side | RseA-GLU77-Main | 20.4 | 73.6 | 53.6 | 49.2 ± 15.5 |
| RseA-VAL116-Main | *Ec*RseP-ASN389-Side | 79.0 | 24.6 | 43.6 | 49.1 ± 15.9 |
| *Ec*RseP-GLY68-Main | RseA-CYS109-Main | 39.2 | 46.4 | 52.8 | 46.1 ± 3.9 |
| RseA-ILE115-Main | *Ec*RseP-ASN389-Side | 9.8 | 71.6 | 48.2 | 43.2 ± 18.0 |
| RseA-CYS109-Main | *Ec*RseP-GLY68-Main | 24.2 | 43.2 | 53.6 | 40.3 ± 8.6 |
| RseA-ASN122-Side | *Ec*RseP-SER363-Main | 0.0 | 52.6 | 63.4 | 38.7 ± 19.6 |
| RseA-GLN119-Side | *Ec*RseP-SER359-Side | 0.0 | 83.0 | 28.0 | 37.0 ± 24.4 |
| *Ec*RseP-ARG265-Side | RseA-VAL148-OT | 0.0 | 96.4 | 1.4 | 32.6 ± 31.9 |
| RseA-GLN119-Side | *Ec*RseP-SER363-Side | 19.8 | 26.0 | 35.6 | 27.1 ± 4.6 |
| *Ec*RseP-TYR378-Side | RseA-MET141-Main | 0.0 | 0.0 | 81.2 | 27.1 ± 27.1 |
| RseA-GLU132-Main | *Ec*RseP-ASP205-Main | 80.8 | 0.0 | 0.0 | 26.9 ± 26.9 |
| *Ec*RseP-ALA47-Main | RseA-GLN79-Side | 6.8 | 0.0 | 72.2 | 26.3 ± 23.0 |
| RseA-THR127-Side | *Ec*RseP-PRO293-Main | 0.0 | 75.6 | 0.0 | 25.2 ± 25.2 |
| RseA-GLN100-Side | *Ec*RseP-GLY45-Main | 14.6 | 0.0 | 57.8 | 24.1 ± 17.4 |
| *Ec*RseP-LYS206-Side | RseA-GLU132-Side | 0.0 | 60.8 | 0.0 | 20.3 ± 20.3 |
| RseA-GLN129-Side | *Ec*RseP-ASP352-Main | 31.4 | 25.6 | 0.0 | 19.0 ± 9.6 |
| RseA-VAL118-Main | *Ec*RseP-SER359-Side | 52.4 | 0.0 | 0.0 | 17.5 ± 17.5 |
| *Ec*RseP-LYS354-Main | RseA-GLN129-Side | 0.0 | 50.8 | 0.0 | 16.9 ± 16.9 |

| **Donor** | **Acceptor** | **RUN-1** | **RUN-2** | **RUN-3** | **Average** |
| --- | --- | --- | --- | --- | --- |
| *Ec*RseP-ASN357-Side | RseA-GLN129-Main | 0.0 | 49.0 | 0.0 | 16.3 ± 16.3 |
| RseA-LYS144-Side | *Ec*RseP-GLU227-Side | 16.8 | 9.6 | 20.2 | 15.5 ± 3.1 |
| *Ec*RseP-LYS46-Main | RseA-PRO80-Main | 0.0 | 34.6 | 0.0 | 11.5 ± 11.5 |
| *Ec*RseP-ASN295-Side | RseA-SER128-Main | 0.0 | 24.0 | 0.0 | 8.0 ± 8.0 |
| *Ec*RseP-ILE304-Main | RseA-VAL148-OT | 8.8 | 4.4 | 9.0 | 7.4 ± 1.5 |
| RseA-ASN122-Side | *Ec*RseP-GLY367-Main | 20.0 | 0.8 | 0.2 | 7.0 ± 6.5 |
| *Ec*RseP-ARG69-Side | RseA-GLU83-Side | 0.0 | 16.2 | 4.8 | 7.0 ± 4.8 |
| *Ec*RseP-ASN295-Side | RseA-SER125-Main | 0.0 | 20.2 | 0.0 | 6.7 ± 6.7 |
| *Ec*RseP-ASN389-Side | RseA-VAL116-Main | 0.0 | 2.0 | 16.6 | 6.2 ± 5.2 |
| RseA-LYS144-Side | *Ec*RseP-GLU373-Side | 0.0 | 17.6 | 0.2 | 5.9 ± 5.8 |
| *Ec*RseP-TYR69-Side | RseA-GLN100-Side | 16.4 | 0.0 | 1.2 | 5.9 ± 5.3 |
| *Ec*RseP-ASN295-Side | RseA-GLN129-Side | 2.8 | 14.6 | 0.0 | 5.8 ± 4.5 |
| RseA-GLN124-Side | *Ec*RseP-GLU453-Side | 1.8 | 2.0 | 13.0 | 5.6 ± 3.7 |
| *Ec*RseP-ASP208-Main | RseA-GLU132-Main | 0.0 | 0.0 | 16.4 | 5.5 ± 5.5 |
| *Ec*RseP-LYS292-Side | RseA-GLU126-Side | 16.0 | 0.0 | 0.0 | 5.3 ± 5.3 |

**Table S3.** Distance restraints applied to the zinc coordination.

| System | Atom pair | Reference distance (Å) | Type |
| --- | --- | --- | --- |
| *Aa*RseP–CyoE | Zn – catalytic water (atom O) | 2.1 | flat-bottomed |
| | Zn – CyoE Ser3 (atom O) | 2.1 | flat-bottomed |
| | Zn – *Aa*RseP His17 (atom NE2) | 2.2 | flat-bottomed |
| | Zn – *Aa*RseP His21 (atom NE2) | 2.2 | flat-bottomed |
| | Zn – *Aa*RseP Asp379 (atom OD1) | 2.1 | flat-bottomed |
| | Zn – *Aa*RseP Asp379 (atom OD2) | 2.1 | flat-bottomed |
| | Zn – *Aa*RseP Glu18 (atom OE1) | 4.5 | flat-bottomed upper wall |
| | Zn – *Aa*RseP Glu18 (atom OE2) | 4.5 | flat-bottomed upper wall |
| *Ec*RseP–RseA | Zn – catalytic water (atom O) | 2.1 | flat-bottomed |
| | Zn – RseA Ala108 (atom O) | 2.1 | flat-bottomed |
| | Zn – *Ec*RseP His22 (atom NE2) | 2.2 | flat-bottomed |
| | Zn – *Ec*RseP His26 (atom NE2) | 2.2 | flat-bottomed |
| | Zn – *Ec*RseP Asp402 (atom OD1) | 2.1 | flat-bottomed |
| | Zn – *Ec*RseP Asp402 (atom OD2) | 2.1 | flat-bottomed |
| | Zn – *Ec*RseP Glu23 (atom OE1) | 4.5 | flat-bottomed upper wall |
| | Zn – *Ec*RseP Glu23 (atom OE2) | 4.5 | flat-bottomed upper wall |

The same reference distances were used for both systems, and a force constant of 2000 kJ $mol^{-1}$ $nm^{-2}$ was applied to all restraints.

**Table S4.** Comparison of the RseP portion of the AF3 models with the experimental structures.

| | ***Aa*RseP(E18Q) model vs 9J83** | ***Aa*RseP wild-type + water model vs 9J83** | ***Aa*RseP wild-type + water model vs 9J82** | **9J82 vs 9J83 (experimental)** | ***Ec*RseP–RseA–$\sigma^E$ + water model vs 7W6X** |
| --- | --- | --- | --- | --- | --- |
| **Cα RMSD after alignment on the TM region (Å)** | | | | | |
| TM region | 0.61 | 0.63 | 0.77 | 0.50 | 0.80 |
| MREβ | 0.99 | 1.02 | 1.22 | 0.68 | 0.75 |
| PDZ-N | 3.64 | 5.92 | 14.31 | 9.99 | 15.25 |
| PDZ-C | 11.53 | 11.36 | 11.51 | 4.48 | 21.10 |
| PCT region | 0.93 | 1.22 | 1.40 | 0.61 | 1.51 |
| Substrate (CyoE residues 1–15) | 1.62 | 1.06 | – | – | – |
| **Cα RMSD after alignment on each domain (Å)** | | | | | |
| PDZ-N | 0.77 | 0.74 | 0.84 | 0.35 | 0.47 |
| PDZ-C | 1.26 | 1.21 | 1.34 | 0.44 | 0.54 |
| **Cα RMSD after alignment on all RseP Cα atoms (Å)** | | | | | |
| Whole RseP | 4.34 | 3.83 | 5.02 | 3.40 | 7.51 |
| **Zinc displacement after alignment on the TM region (Å)** | | | | | |
| Zn | 0.9 | 0.72 | 0.76 | – | 0.87 |

Cα atoms of the following residues were used. TM region: *Aa*RseP 1–28, 84–112, and 353–429; *Ec*RseP 1–33, 94–122, and 376–447. MREβ: 32–66 and 37–72. PDZ-N: 123–205 and 129–220. PDZ-C: 209–289 and 224–306. PCT region: 300–351 and 323–374. Whole RseP: 1–429 and 1–447. *Aa*RseP residue 151 was excluded because its backbone nitrogen is absent from the experimental models. Construct-derived C-terminal residues were not included. The substrate comparison assumes that the N-terminal residue of the cryo-EM model (P3) corresponds to CyoE residue 1; 9J82 contains no substrate. RMSDs were calculated using the RMSD Tool in VMD. –, not compared.

**Table S5.** Zinc coordination distances (Å) in the experimental structures and the AF3 models.

**(A) *Aa*RseP–CyoE**

| Atom pair | 9J83 (E18Q) | 9J82 (wild type) | AF3 model, E18Q | AF3 model, wild type + water |
| --- | --- | --- | --- | --- |
| Zn – His17 | 2.3 | 2.0 | 2.0 | 2.0 |
| Zn – His21 | 2.3 | 2.0 | 2.1 | 2.0 |
| Zn – Asp379 OD1 | 2.0 | 2.0 | 2.0 | 2.1 |
| Zn – Asp379 OD2 | 2.0 | 2.0 | 2.6 | 2.7 |
| Zn – CyoE Ser3 O | 2.3 | – | 3.1 | 3.9 |
| Zn – water O | – | – | – | 2.1 |

**(B) *Ec*RseP–RseA**

| Atom pair | 7W6X (batimastat bound) | AF3 model, $σ^E$ + water |
| --- | --- | --- |
| Zn – His22 | 2.1 | 2.0 |
| Zn – His26 | 2.1 | 1.9 |
| Zn – Asp402 OD1 | 2.0 | 2.3 |
| Zn – Asp402 OD2 | 2.1 | 2.8 |
| Zn – RseA Ala108 O | – | 3.5 |
| Zn – water O | – | 2.4 |
| Zn – batimastat O1 | 2.2 | – |
| Zn – batimastat O2 | 2.2 | – |

–, atom absent. Water molecules are not modeled in 9J82 or 9J83, and 9J82 contains no substrate. In 9J83, the CyoE residue is assigned under the residue correspondence described for Table S4. In the wild-type *Aa*RseP–CyoE model predicted without water, the Zn – CyoE Ser3 O distance is 3.7 Å. After alignment on the TM region, the water oxygen and the Ala108 carbonyl oxygen of the *Ec*RseP–RseA model were 1.0 and 1.5 Å from batimastat O2 and O1 of 7W6X, respectively.

**Table S6.** Hydrogen bonds between PDZ-C and the substrate C terminus before the simulations.

| Donor | Acceptor | AF3 model (Å) | Minimized (Å) | Hydrogen bond after minimization | MD occupancy (%) |
| --- | --- | --- | --- | --- | --- |
| ***Aa*RseP–CyoE** | | | | | |
| *Aa*RseP Ile285 N | CyoE Ala28 OT | 2.9 | 2.7 | Yes | 84.9 |
| *Aa*RseP Leu287 N | CyoE Ala28 OT | 2.7 | 2.8 | Yes | 69.4 |
| *Aa*RseP Gly286 N | CyoE Ala28 OT | 3.0 | 2.7 | No | 60.5 |
| CyoE Ala28 N | *Aa*RseP Leu287 O | 3.0 | 3.1 | Yes | 77.2 |
| ***Ec*RseP–RseA** | | | | | |
| *Ec*RseP Gly303 N | RseA Val148 OT | 2.8 | 2.6 | No | 86.8 |
| *Ec*RseP Val302 N | RseA Val148 OT | 3.1 | 2.8 | Yes | 82.7 |
| RseA Val148 N | *Ec*RseP Ile304 O | 2.7 | 2.9 | Yes | 82.1 |
| *Ec*RseP Ile304 N | RseA Val148 OT | 2.9 | 2.9 | Yes | 7.4 |

Donor–acceptor heavy-atom distances in the AF3 models (wild-type *Aa*RseP with water; *Ec*RseP–RseA with $\sigma^E$ and water) and after energy minimization in the membrane. OT, the nearer of the two C-terminal carboxylate oxygens. The AF3 models contain no hydrogen atoms. In the minimized structures, hydrogen bonds were assigned using the criteria applied to the trajectories (donor–acceptor distance ≤3.5 Å and angle within 30°). MD occupancies are the means of the three runs (Table S2).
